# Design limits on disease inference from integrated expression atlases

**DOI:** 10.64898/2026.12.19.775430

**Authors:** Ya-Bing Yang, Lu Wang, Jing-Cheng Feng, Jia-Lin Tang, Wan-Yang Sun, Shu-Hua Ouyang, Yi-Fang Li, Yu Bai, Oscar Junhong Luo, Yun-Feng Cao, Hao Gao, Rong-Rong He

## Abstract

Integrated expression atlases are increasingly used to compare patients with healthy donors, yet these comparisons often set patients from one study against healthy donors from others. Here we show that across laboratories such comparisons reflect differences between studies more than the disease. When healthy donors of one study were compared with those of others, a median 43% of genes in lung and 47% in brain differed, where 1% is expected by chance. When patients are compared with healthy donors of other studies, the same differences enter the result and mask the difference between disease and health. Linear corrections and conventional machine learning brought the estimate little closer to the effect measured within a study, and deep learning only part of the way, in some cohorts. Only patients and healthy donors processed together separate a disease from its study, and we provide a tool that quantifies how many donors effectively support each comparison. Of the disease labels in CELLxGENE, 16% could not be linked to healthy donors, even indirectly, and 60 patients with COVID-19 among 2.28 million lung cells had the precision of about five patients and five controls. For diseases without healthy donors of their own, differences between healthy studies provide a null that lowered the median share of genes called without disease from 3.7–47% to 0.05–3.2%. Reading an atlas as a case–control resource therefore requires grading each comparison by its design, and processing healthy donors with every disease cohort.

---

Single-cell atlases now combine donors from many contributing studies.^1^ CELLxGENE Discover,^2^ for example, holds 1,635 human datasets with standardized labels for disease, tissue and cell type. Built for annotation and reference mapping, atlases are also read as case–control resources. A disease cohort is compared against the atlas’s healthy donors, similarities between diseases are computed from the pooled data, corpus-wide tools contrast any two groups of cells,^3,4^ and patient-level models are trained to predict disease labels across thousands of patients.^5^ The bulk analogue is older and widely used. Web servers^6,7^ contrast tumours of The Cancer Genome Atlas (TCGA)^8^ with normal tissue of the Genotype-Tissue Expression project (GTEx).^9^ Including batch as a covariate in the statistical model can adjust for batch differences when patients and controls share batches.^10^ In many case–control uses of an atlas they do not. The patients come from one source (the study, laboratory or processing batch that handled a donor’s sample) and the healthy donors from others, as in a trial in which one hospital enrolled all the patients and other hospitals all the controls. To what extent the result of such a comparison is driven by differences between sources rather than by the disease, and what the comparison can support, has rarely been measured.

Experimental biology handles batches by design. Controls are processed alongside treated samples, and multicentre trials are stratified by centre,^11^ so that each comparison is made within a block, a set of samples handled together.^12^ Data deposited in public repositories rarely keep this design, and correction methods were built to restore comparability afterwards, first for microarrays^13^ and then as a routine step of single-cell integration. When groups are unbalanced across batches, removing batch effects while retaining the group and then analysing the corrected data as if it were raw can overstate the evidence for group differences.^14^ Treating each cell as an independent replicate is a second source of false discoveries, because the cells of one donor are not independent samples.^15^ Confounding of batch with biological group has been documented in published single-cell studies,^16^ using a healthy atlas in place of matched controls can introduce false discoveries of disease-associated cell states,^17^ and the differentially expressed genes of one Alzheimer disease dataset predict case–control status in other datasets poorly.^18^ The principle that patients and controls must share batches is long established, but many atlases already in use do not follow it. For these atlases we ask how closely a comparison with pooled controls reproduces the disease effect measured within a study, whether any method can bring it closer, and which disease comparisons an atlas can support.

An atlas already holds what is needed to answer these questions. Some of its sources contain both patients and healthy donors, processed together, as a standard biological experiment requires. The disease effect measured inside such a source is a reference against which a comparison with pooled controls, and any correction of it, can be scored. Which comparisons an atlas supports follows from where its healthy donors sit. Where the source that contributed a disease also holds healthy donors of the same tissue and cell type, the two groups can be compared directly. Where it does not, the disease is nested in its source and can be compared with healthy donors only through a chain of sources that share diseases. Where no such chain exists, no statistical model can separate the disease from the source without further assumptions (a violation of what causal inference calls positivity^19^).

This is an incomplete block design, with diseases as treatments and sources as blocks. Its theory gives the precision of each comparison from the numbers of donors in each source,^20^ as it does when two treatments never tested in the same trial are compared through a network of trials.^21^ Applied to an atlas, this theory shows from the donor table alone which diseases can be compared with healthy donors, and how precisely.

Here we quantify how far comparisons in integrated atlases reflect disease and how far they reflect the studies that contributed the donors. We analysed 11 single-cell atlases, six brain cohorts, an independent blood cohort, the CELLxGENE corpus and the TCGA–GTEx matrix. With sources that hold both patients and healthy donors as the reference, we measured how much of a disease effect survives a comparison with pooled controls, and tested whether batch correction, machine learning or a larger control pool can recover it. We then used the donor table of each atlas to determine which disease comparisons it supports and how precisely, and what the table explains in routine analyses. On this basis we developed a scheme that grades disease comparisons and a calibration for those without controls of their own. We implemented both in our software, neff, to guide the use of existing atlases and the design of new disease cohorts.

## Pooled controls measure the source

We first made the atlas comparison in the absence of disease. In four atlases, the brain cohorts and an independent blood cohort, we took only healthy donors and compared those of one source with those of the other sources, treating each donor as one sample. Such a comparison is a negative control, a routine precaution of laboratory experiments that observational studies use to calibrate their estimates.^22,23^ Every gene that the test reports as different in such a comparison (a call) reflects a difference between sources, in how the samples were handled or in who the healthy donors were, and none reflects the disease. Across laboratories, a median 43% of genes in lung and 47% in brain differed at P < 0.01 in a t-test, where 1% is expected by chance. Across batches within one study or consortium, 3.7% to 19% did (Table 1).

**Table 1.**
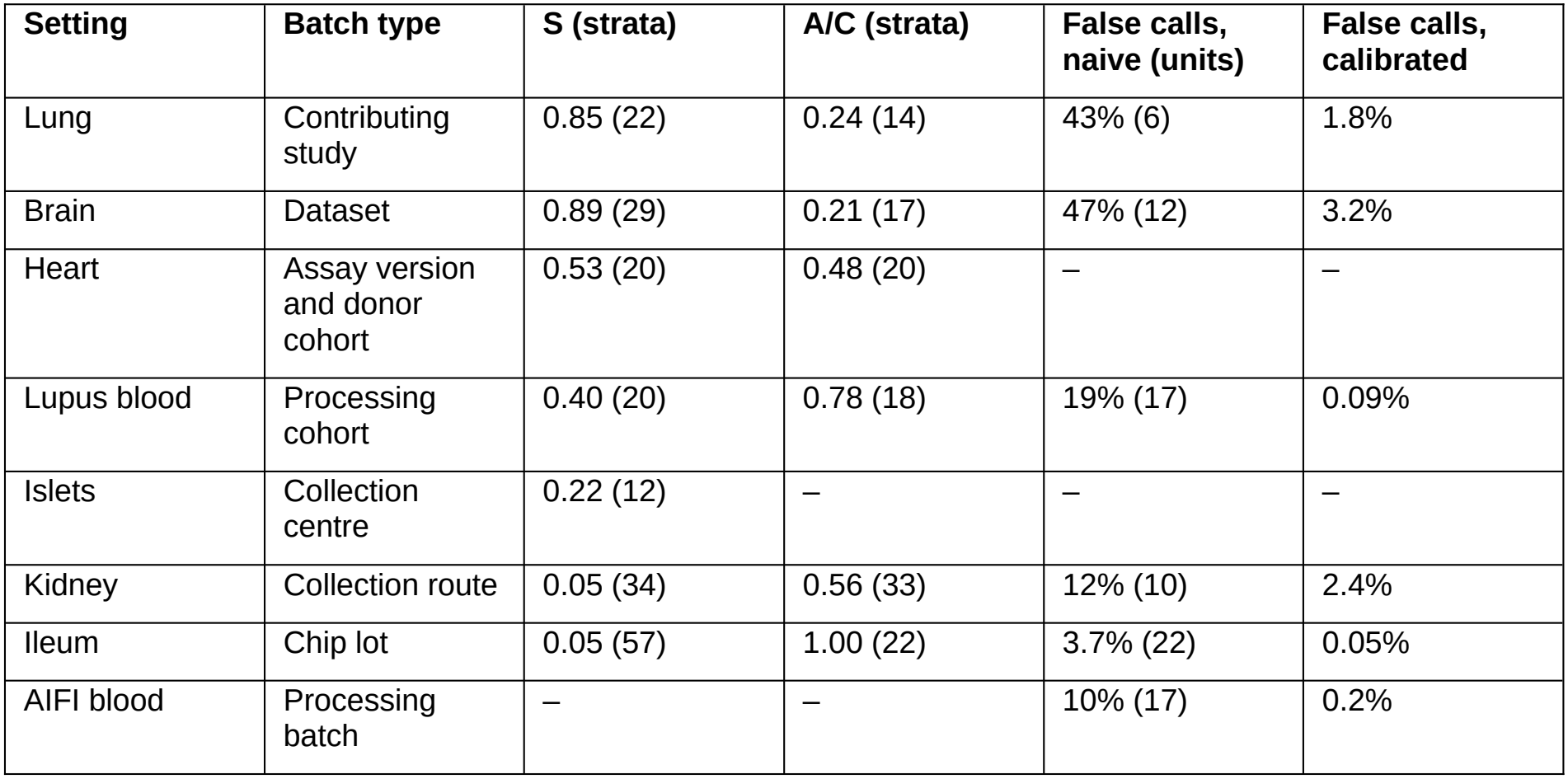
| The pooled-control estimate and its calibration by batch type.

We next measured how well a disease effect survives the same comparison. This requires the effect measured inside one source, with affected and healthy donors that were processed together. Seven settings supplied such a within-source reference, six atlases and the brain cohorts. In each such source we made three comparisons, each a difference in mean expression computed gene by gene (Fig. 1a). The within-source reference compares the affected donors with the source’s own healthy donors. The pooled-control estimate compares them with healthy donors from other sources (external controls), as an atlas user does. The sham contrast compares the source’s own healthy donors with the external controls, a healthy-versus-healthy comparison whose true disease effect is zero.

**Fig. 1.**
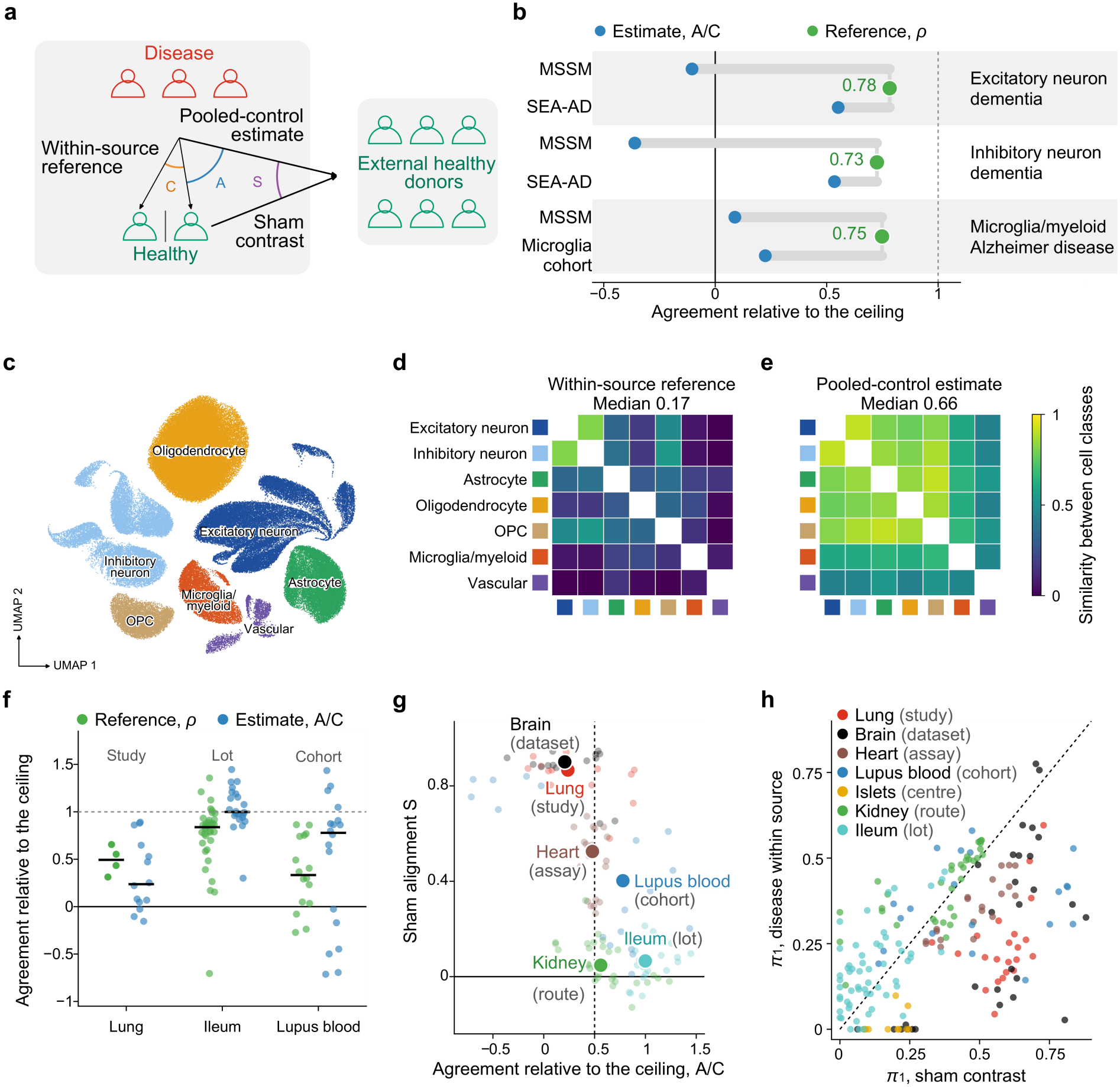
| Pooled controls measure the source. **a**, The three contrasts and the cosines between them: C between two halves of the within-source reference, A between the pooled-control estimate and the reference, S between the sham contrast and the pooled-control estimate. **b**, Brain disease–cell-class pairs in which two cohorts hold references with C above 0.5. Blue, A/C of each cohort; green, consistency ρ of the two cohorts’ references. **c**, Cells of the MSSM cohort in the released embedding. **d**, **e**, Similarity between the disease effects of two cell classes in MSSM, for the within-source reference (d) and the pooled-control estimate (e). **f**, The two quantities of **b** in three further settings, with C above 0.2. Green points, pairs of sources in one disease and cell type; blue points, strata; bars, medians. **g**, S against A/C for strata with C above 0.2. Large markers, medians; dashed line, A/C = 0.5. **h**, π1 (estimated fraction of non-null genes) of within-source contrasts against size-matched sham contrasts. Points, strata; dashed line, identity.

The comparison with pooled controls adds two differences together, gene by gene, the disease effect that the reference measures and the source difference that the sham contrast measures. We asked which of the two it resembles. Each resemblance is a cosine over genes, which is 1 when two sets of differences point the same way and 0 when they are unrelated. The agreement A is the cosine of the pooled-control estimate with the within-source reference. Because the reference is itself noisy, we measured how well it reproduces itself. C is the cosine between references built from two halves of the donors. We use C as the ceiling for A, so that an A/C of 1 means that the estimate matches the reference as well as one half of the reference matches the other (A/C can exceed 1 and is not the fraction of the effect recovered). The sham alignment S is the cosine of the estimate with the sham contrast, which has no disease in it. S does not involve the reference. An estimate that measures the disease has A/C near 1 and S near 0, and one that measures the source has S near 1. We computed these scores for each stratum (one disease in one tissue, cell type and source), and compared two cohorts’ references for the same disease in the same way (the consistency ρ).

In brain, the disease effect measured within one cohort was reproduced in another, and the comparison with pooled controls did not reproduce it. We combined six CELLxGENE datasets of Alzheimer disease or dementia that hold their own healthy donors, taking each dataset as a source, and compared the four from dorsolateral prefrontal cortex. These were the PsychAD cohorts of the Mount Sinai brain bank (MSSM) and the Rush Alzheimer’s Disease Center (RADC), the Seattle atlas (SEA-AD), which draws on a different brain bank, and a microglia cohort. The within-source references were reproducible (in the largest cohort, MSSM, C for Alzheimer disease was 0.66 to 0.92 across cell classes) and agreed between cohorts. For the three disease–cell-class pairs with reproducible references in two cohorts, the consistency ρ was 0.73 to 0.78 (Fig. 1b).

The pooled-control estimate did not follow these references. Over the brain strata with the most reproducible references, its median A/C was 0.17 and its sham alignment S was 0.90 (Extended Data Fig. 1a). The result held over all strata of the four cohorts (S 0.89 and A/C 0.21; Table 1) and within each of the three cohorts with a reproducible reference (Extended Data Fig. 1a). Lung gave the same result (S 0.85 and A/C 0.24; Table 1). The source difference is also shared between cell types. In MSSM (Fig. 1c), the disease effects of two cell classes resembled each other little when each was measured against the cohort’s own healthy donors (median similarity 0.17 over the 21 pairs of classes; Fig. 1d). Measured against pooled controls they resembled each other as much as two sham contrasts did (0.66 for both; Fig. 1e), so that one source difference appears as a disease signature common to every cell type.

The comparison with pooled controls lost less of the disease effect when the sources were batches within one study or consortium than when they were separate laboratories. The references of two sources agreed best across ileal chip lots (ρ = 0.84) and less across lung studies and lupus processing cohorts (median ρ = 0.49 and 0.33; Fig. 1f). S was 0.85 or more across laboratories and 0.05 to 0.53 under the finer batch types. A/C was 0.21 to 0.24 across laboratories and 0.48 to 1.00 under the finer batch types (Fig. 1g and Table 1). Between laboratories the source difference also reached more genes than the disease did. In lung a median 60% of genes were estimated to differ between healthy donors of different studies, against 22% between patients and healthy donors of the same study (the non-null fraction, π_1_;^24^ Fig. 1h and Extended Data Fig. 1b).

The effects of the donors’ age and sex, estimated within sources, amounted to 5% or less of the source difference. Reweighting the donors of each source to the age and sex composition of the others changed its size by 1% or less in lung, brain, lupus blood and ileum and did not reduce it in kidney. Adding ethnicity in lupus blood or smoking in lung did not change it. In lung, leaving out the quarter of healthy donors whose tissue was tumour-adjacent raised the median A/C from 0.24 to 0.38, but by a median of only 0.05 within a stratum.

Controls taken from other sources also set studies of one disease against each other. In seven pairs of brain or lung cohorts, each cohort held its own patients and healthy donors for the same cell types. Against their own controls, the two cohorts of a pair reached opposite conclusions on a median of only 2 genes (1.7% of the genes that both called at P < 0.01). With one pool of healthy donors from third sources serving both cohorts, the number was 174 (13%). APOE in microglia shows how the controls decide the answer. In Alzheimer disease it was raised in both MSSM and SEA-AD against their own controls (+0.69 and +0.60 log_2_ units) and lowered in both against the shared pool (−1.85 and −0.66). Against the healthy donors of all other cohorts it was lowered in MSSM and raised in SEA-AD (−1.33 and +1.33; Extended Data Fig. 2a).

## Batch correction and larger control pools recover little

We next asked whether the disease effect can be recovered from the data an atlas user holds, the affected donors of one source and the healthy donors of the others. Batch effects are usually handled by including the source in the statistical model. That is impossible here, because all the patients are in one source, so that source and disease coincide. The model itself then makes little difference. Seven standard pseudobulk pipelines run without a source term, among them DESeq2, edgeR and limma, changed A/C by only −0.10 to 0.08 from its value for a plain difference of means (Supplementary Table 1a). What remains is to correct the data before the comparison. A correction that worked would move the pooled-control estimate away from the source and towards the disease, so that S would fall towards 0 and A/C would rise towards 1.

We applied eight corrections and scored each on whether it kept the disease effect (its agreement A with the within-source reference; Fig. 2a) and whether it removed the source difference (its alignment S with the same correction’s output for the sham contrast; Fig. 2b). None moved the estimate towards the disease. Where S fell, the six corrections of Fig. 2a,b changed A by −0.17 to 0.05. Centring each source, or per-source location–scale standardization within each stratum (the ComBat model^13^ without its empirical-Bayes step or protected covariates), removed the disease together with the source. A random-effects fit left both scores unchanged, because the effect of the disease source is the one quantity the data do not inform. Removal of unwanted variation (RUV) and subspace projection lowered S in lung and left A unchanged, and corrections anchored on control genes or housekeeping genes lowered S in lung and brain and changed A by −0.02 to 0.01. Across all corrections and settings, a larger drop in S did not come with a larger gain in A, and the largest median paired gain in A was 0.05 (Fig. 2c).

**Fig. 2.**
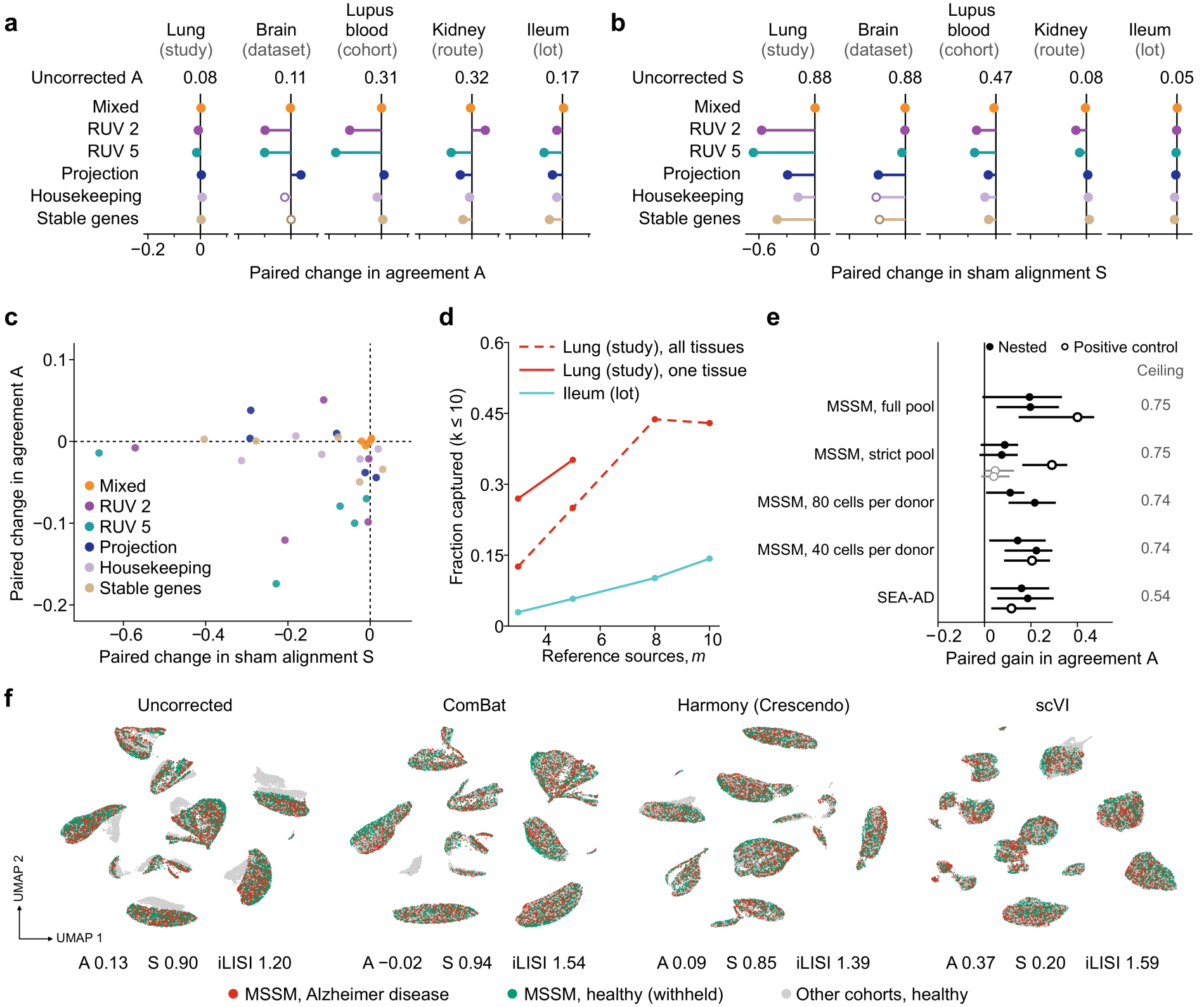
| Batch correction recovers little. **a**, **b**, Median paired change in agreement A (a) and sham alignment S (b) from the uncorrected estimate, for six linear corrections in five batch types. Mixed, random-effects fit; RUV 2 and RUV 5, two and five factors removed; housekeeping and stable genes, control-gene corrections. Open circles, 5 of the 29 brain strata. S uses halves of the within-source controls here and thirds in Table 1, so uncorrected values differ by up to 0.07. **c**, The changes of **a** and **b** against each other, one point per correction and batch type. **d**, Fraction of a healthy source’s effect within the span of the effects of m other sources (k ≤ 10 dimensions), medians; lung studies within one tissue or with all tissues pooled. **e**, Paired gain in A of scVI with a batch key over the uncorrected estimate, with the cohort’s own healthy donors withheld from training (nested, one point per seed) or half of them returned (positive control). Lines, 95% bootstrap intervals; grey, 400 halvings; strict pool, without RADC’s healthy donors; 80 and 40 cells, the most taken per donor and cell class; right, median C. **f**, UMAP of the MSSM benchmark before and after batch correction of all 14,878 genes, with equal numbers of cells per group. Below, A and S, medians over MSSM’s seven cell classes, and the integration LISI (iLISI) between MSSM and the other cohorts (1, unmixed; 1.8, fully mixed).

These corrections lowered S without raising A because a correction learned from other sources can remove only the part of a source’s effect that those sources share. Among healthy lung donors of one cell type, with the studies’ tissues merged, the effect of a laboratory was reproducible (median split-half cosine 0.84), yet a median 0.43 of it lay within the span of the other laboratories’ effects (0.35 within one tissue), and this fraction levelled off from 8 reference sources on (Fig. 2d). The remainder was itself reproducible (Extended Data Fig. 3a), and removing the shared part from both the estimate and the reference changed the median A by −0.04 to 0.01 (Extended Data Fig. 3b). The part of a laboratory’s effect that is specific to that laboratory, typically more than half of it, stays in the estimate after a linear correction.

A generative model moved the estimate part of the way towards the disease effect. scVI,^25^ a deep generative model of single-cell counts, was trained with the source declared as the batch and with the evaluated cohort’s own healthy donors withheld. In MSSM it raised A by 0.19 and 0.20 for its two training seeds (95% intervals −0.01 to 0.33 and 0.05 to 0.32), to about half of the ceiling C. In SEA-AD it raised A by 0.16 and 0.19, and it lowered S in both (Fig. 2e, Extended Data Fig. 3c and Supplementary Table 1b). Of the other cell-level methods tested, scANVI^26^ moved A about as far as scVI, whereas Harmony,^27^ MrVI^28^ and CellANOVA^29^ changed A little, as did scVI without the batch key. In an embedding of the cells, ComBat, Harmony and scVI each mixed MSSM with the other cohorts more than before correction, but only scVI raised A (Fig. 2f). How well cohorts mix in an embedding, one of the scores by which integration methods are judged,^30^ does not show whether the disease estimate has been corrected.

The gain depended on which healthy donors were in the external pool. The pool for MSSM included the healthy donors of RADC, processed by the same consortium. Without them the gain in A fell by half or more, to 0.09 and 0.07 (0.05 and 0.04 with 400 halvings). In lung, scVI raised A by 0.19 for fibrosis in the Kaminski study^31^ but by only 0.02 for chronic obstructive pulmonary disease (COPD) in the same study, and lowered it by 0.10 for fibrosis in the Banovich study^32^ (Extended Data Fig. 3d). Returning half of MSSM’s own healthy donors to training, as a positive control, doubled the gain (to 0.40; Fig. 2e), but in SEA-AD it did not raise it.

We asked how much a few healthy donors of its own are worth to a source. Over 70 strata from 11 sources of lung, brain and lupus blood, external healthy donors gave a median A of 0.11, or 0.12 after scVI. Three healthy donors of the source itself gave 0.24 and did better than the external donors, with or without scVI, in 46 of the 70 strata in each case (Supplementary Table 1c). Adding scVI or external healthy donors to these three raised A by a median of 0.02 or less (Extended Data Fig. 4 and Supplementary Table 1c,d). For sources with no healthy donors, we trained a supervised network on other tissues to predict the missing healthy profile (the healthy-profile network, HPN), which scored higher than no correction in only 4 of 17 strata (Supplementary Table 1e). Where sources differ, neither external healthy donors nor a model replaces a source’s own healthy donors.

Enlarging the control pool did not reduce the source difference. Across pools of up to 10 healthy lung sources and 14 ileal chip lots, the non-null fraction π_1_ of the sham contrast did not fall (Extended Data Fig. 3e). More sources average the effects of the control sources, but not the effect of the one source that holds the patients.

## The donor table gives the effective sample size n_eff_

Because a comparison with pooled controls measures the source, a disease has to be compared with healthy donors inside sources, directly or through paths that link sources. We therefore asked which disease comparisons the design of an atlas supports, and how precise they can be. Within each tissue and cell type we treated donors, not cells, as replicates.^15^ A donor’s expression of a gene was modelled as the sum of a disease effect, a source effect and donor noise, so that the design can be drawn as a graph in which each disease, and the healthy state, is joined to every source that holds such donors (Fig. 3a). A disease can be compared with healthy donors only if a path in this graph connects them.

**Fig. 3.**
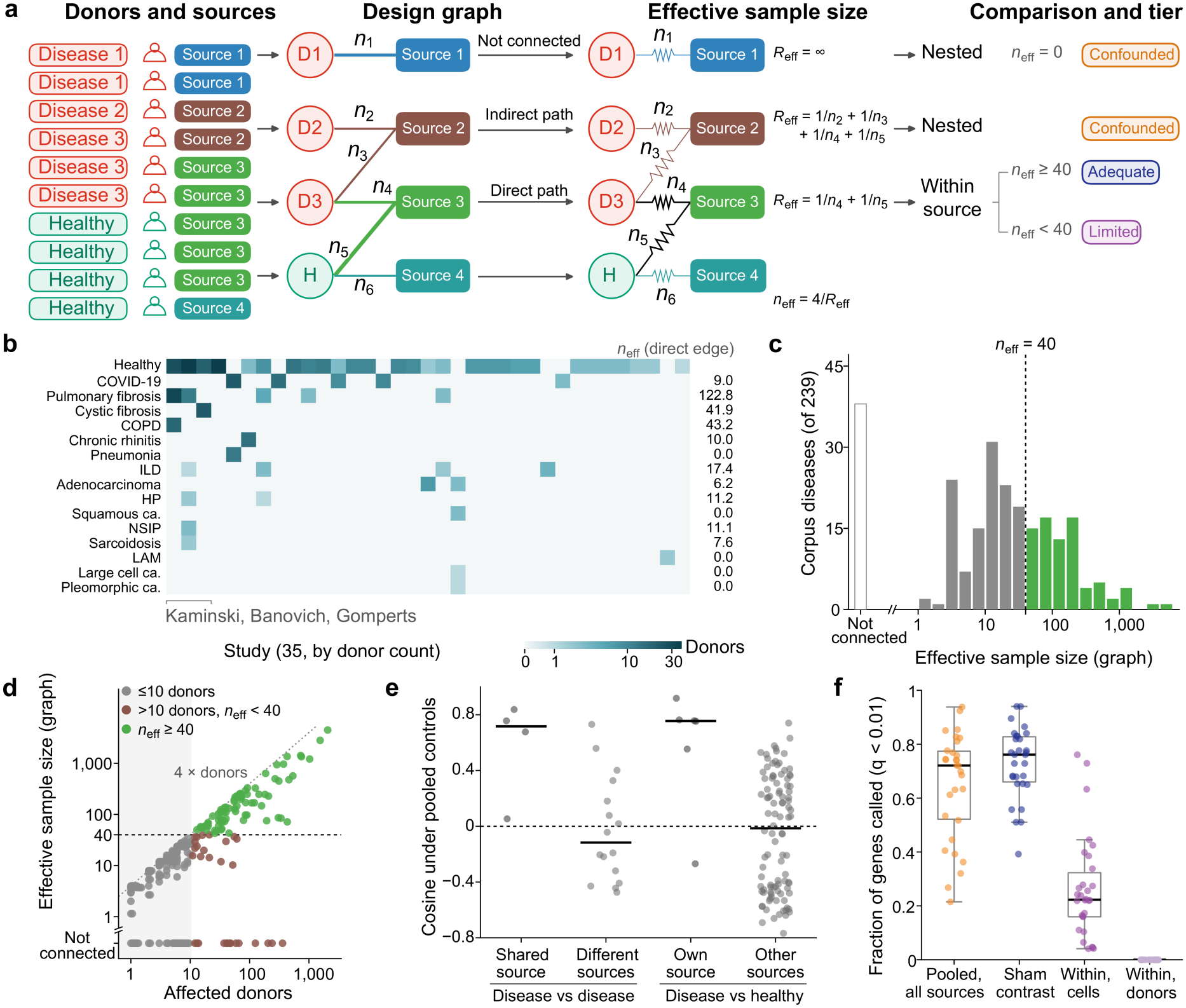
| Effective sample size from the donor table and the routine analyses it explains. **a**, An illustrative design. Diseases (D1 to D3) and healthy donors (H) are joined to their sources in a bipartite graph whose edges carry donor counts n1 to n6. Each edge conducts in proportion to its donor count, and the effective resistance Reff between a disease and H gives neff = 4/Reff. D1 and D2 are nested in sources without healthy donors and are confounded, whatever their graph neff. D3 is compared within source 3 and graded by its direct edges (black resistors), as in Box 1. b, Donors per disease in the 35 studies of the Human Lung Cell Atlas, with the direct-edge neff of each disease on the right. COPD, chronic obstructive pulmonary disease; ILD, interstitial lung disease; HP, hypersensitivity pneumonitis; NSIP, non-specific interstitial pneumonia; LAM, lymphangioleiomyomatosis; ca., carcinoma. **c**, Distribution of neff over the 239 single-disease labels in the 1,635 human CELLxGENE datasets, in logarithmic bins with an edge at 40. Open bar, labels not connected to healthy donors. **d**, neff against affected donors for the same labels. Dotted line, the limit as healthy donors are added (4 × affected donors); shaded, 10 or fewer affected donors; coincident points are offset to the right. **e**, Cosine between disease effects estimated against pooled controls in lung, for pairs of diseases and for a disease against the healthy donors of its own or other sources. Points, pairs, each the median over at least three shared cell types; lines, medians. **f**, Fraction of detected genes called in 30 lung strata by a cell-level test pooling all sources, the same test on a sham contrast, and cell-level and donor-level tests within the source. Boxes, quartiles and median; whiskers, 1.5 times the interquartile range.

The same graph gives the precision of the comparison. We express it as an effective sample size, n_eff_, the number of donors in a balanced study within one source that would have the same precision. Five affected and five healthy donors in one source give n_eff_ = 10. More cells from the same donors do not raise it, and healthy donors from sources that hold no affected donors add nothing. n_eff_ describes how many donors effectively stand behind the within-source reference, and so how reproducible it can be (the ceiling C). It does not describe a comparison with pooled controls, whose agreement A was low because of the source and not for want of donors. To compute n_eff_, read each link as an electrical conductor that conducts in proportion to its donor count. Then n_eff_ = 4/R_eff_, where R_eff_ is the effective resistance between the disease and the healthy donors, the scale used in case–control genetic association. We checked the prediction against a donor bootstrap in lung (Extended Data Fig. 5a). We use 40 as a screening line, the precision of 20 affected and 20 healthy donors compared inside one source, with which a two-sample test has 80% power for a difference of 0.9 standard deviations at P < 0.05.

In the Human Lung Cell Atlas,^1^ with contributing study as the source, few diseases had healthy donors in their own studies (Fig. 3b). Only 3 of 15 lung diseases had a study holding five affected and five healthy donors. Two diseases show the range, counting only the studies that hold both groups (the direct edges of the graph) and taking all tissues and cell types together. Pulmonary fibrosis, present in five studies with controls, reached n_eff_ = 123. COVID-19 had 60 affected donors in an atlas of 2.28 million cells, but only one of the five studies holding them also holds healthy donors, so its n_eff_ was 9.0, the precision of about five patients compared with five controls. Atlas size does not set the precision of its disease contrasts.

The shortfall holds across the CELLxGENE Discover corpus. Of its 239 single-disease labels, 16% could not be compared with healthy donors by any path (n_eff_ = 0) and 67% in all had n_eff_ below 40 (Fig. 3c). These shares are optimistic, because they count paths through other diseases, take the tissues of a dataset together, and count donors deposited more than once each time. Many connections also rest on very few donors. Removing a single donor record disconnects 26 of the 201 connected labels^33^ (Extended Data Fig. 5b). For most labels, more healthy donors would not be enough. Of the 160 labels below 40, 130 have 10 or fewer affected donors and would stay below it however many controls were added (Fig. 3d).

## The donor table explains artefacts of routine atlas analyses

The donor table also explains results of routine atlas analyses that would otherwise be read as biology. One is the similarity between diseases. Among seven lung diseases, each estimated against pooled controls, two diseases looked alike when the design graph joined them to the same source (median cosine 0.72) and not when it did not (−0.12), and the nearest neighbour of every disease, among the other diseases and the healthy donors of each source, shared its source (Fig. 3e). The estimate for a disease resembled the sham contrast of its own source. The similarities follow which diseases share a source, which the donor table records.

The corpus-wide differential-expression test^3^ pools cells across all sources and contrasts two groups of cells with Welch’s t-test, ignoring both the donor and the source of each cell. On the lung atlas, in the strata with a within-source reference, our implementation of it called a median 72% of detected genes for a disease at q < 0.01, and 76% for a sham contrast (Fig. 3f). Each omission inflates the calls. Within one source, the fraction of genes called was 0% with donors as samples and 22% with cells as samples, and with cells pooled across laboratories it was 72%. Three further atlases showed the same gradient, although in lupus blood 0.80 of the pooled test’s top 100 genes were confirmed by the within-source reference (Extended Data Fig. 6a–c).

We tested whether a classifier trained on an atlas learns the disease or the source. From healthy donors’ expression alone, a classifier identified their source in every tissue and cell type tested (accuracy 0.97 to 1.00; Extended Data Fig. 6d). For pulmonary fibrosis, which has the highest n_eff_ of the lung diseases, the area under the receiver operating characteristic curve (AUROC) was 0.95 when donors were split at random and 0.79 when a whole source was held out (Extended Data Fig. 6e). A classifier trained to separate the patients of one study from pooled controls gave that study’s own healthy donors, who do not have the disease, a median disease score of 0.999, against 0.30 when the classifier was trained within the source (Extended Data Fig. 6f).

Comparisons between cell types are protected. They are made within donors, so the part of a source difference that two cell types share cancels. Across six atlases the source difference was a median 0.3% to 24% of the difference between two cell types and exceeded it in none of 346 comparisons, whereas within one cell type it was 0.2 to 29 times the disease effect (Extended Data Fig. 7a,b). The protection holds only when both cell types come from the same donors. When the reference cell type was taken from other sources, 58% of the top 100 marker genes were replaced in lung and 18% to 33% in brain, lupus blood and heart, against 5% to 19% with a reference from the same source, with no such increase in kidney or ileum (Extended Data Fig. 7c). Cell states found mainly in the patients of a few studies are exposed to this (Extended Data Fig. 7d).

A single study is not exempt when its own batches are nested with disease. In three atlases whose donor tables record a processing batch, we compared the patients from one set of batches with the healthy donors from a different set, so that no batch held both groups. In every cell type the disease contrast then reproduced less well between two halves than when each half drew on every batch (Extended Data Fig. 8a), and in lupus blood it aligned with the sham contrast, as it did not in kidney or ileum (Extended Data Fig. 8b).

The same reading applies to bulk compendia, where the table of samples takes the place of the donor table. A widely used bulk analysis compares TCGA tumours with GTEx normal tissue, the operation offered by the GEPIA family of web servers.^6,7^ In the table of samples the two consortia share no source, and only the adjacent normal tissue of TCGA was processed with the tumours. We re-examined the analysis on the uniformly reprocessed TCGA–GTEx matrix those servers use, for 12 cancer types, with tumour against adjacent normal tissue from TCGA as the reference, tumour against GTEx as the pooled-control estimate and adjacent normal against GTEx as the sham contrast. A GEPIA-style gene list computed against GTEx alone (GEPIA’s default pool adds adjacent normal tissue) was a median 1.6 times longer than the within-TCGA list, and 31% of its entries were absent from the reference (Extended Data Fig. 8c). Because the difference between a tumour and normal tissue is large, the pooled-control estimate still followed the reference (A/C 0.63), but it aligned at least as closely with the sham contrast (S 0.67; Extended Data Fig. 8d), so uniform reprocessing had not removed the source difference. Adjacent normal tissue also differs biologically from normal tissue of people without a tumour,^34^ which bears equally on bridging the two consortia through it.^35^

Outside cancer the estimate against GTEx did worse. Two RNA-seq cohorts, idiopathic pulmonary fibrosis lung and active tuberculosis blood, hold their own controls, so their sample tables support a comparison within the cohort. Compared with GTEx instead, the patients gave almost the same answer as the cohort’s own controls compared with GTEx (cosine 0.96 and 0.86). Its A/C was 0.28 in lung and 0.18 in blood, and it called about 10 times as many genes as the reference in lung and 6 times as many in blood (Extended Data Fig. 8d). Established markers were among the genes affected. In fibrotic lung the surfactant gene SFTPC was lower than in the cohort’s own controls (−1.30 log_2_ units) and higher than in GTEx lung (+2.73), and MMP7, a blood marker of the disease,^36^ was higher than in the cohort’s own controls (+0.96) and slightly lower than in GTEx lung (−0.33). A second cohort sided with the cohort’s own controls for both genes (Extended Data Fig. 2b). Each of these artefacts could have been foreseen from the table of donors or samples, before any expression was analysed.

## Grading comparisons by n_eff_ and calibrating the rest

Atlas users have lacked a way to tell whether a disease comparison is supported. We developed a grading for each disease in each tissue and cell type, with three tiers, adequate, limited and confounded (Fig. 4a and Box 1). The donor table sets the tier by how many patients and healthy donors share a source, and expression enters only to test whether the sources of an adequate comparison agree. The neff software reports the tier and the effective sample size.

**Fig. 4.**
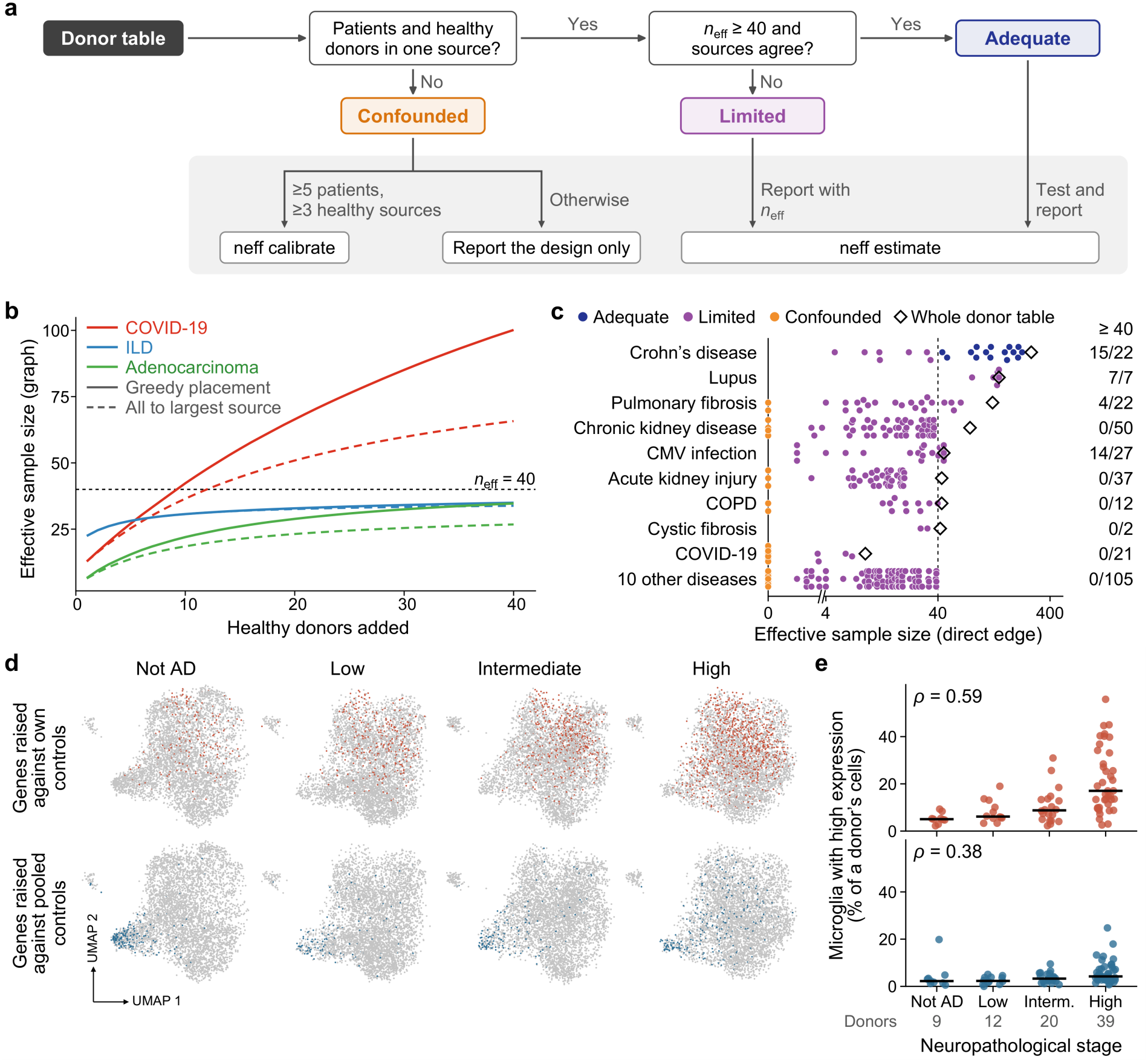
| Grading comparisons by neff. **a**, Reading a disease contrast from the donor table, following Box 1, with the recommended analysis and its neff command below each tier. For neff of 40 or more, adequate requires ρ above 0.5 where agreement can be tested and, where it cannot, one source reaching 40 alone. Estimation is within sources, with the source as a covariate. Calibration reports the genes that exceed the differences between healthy sources. **b**, neff as healthy donors are added for COVID-19, interstitial lung disease (ILD) and lung adenocarcinoma in the lung atlas, by greedy placement or all to the largest source. **c**, Direct-edge neff of 305 comparisons. Points, one disease in one tissue and cell type, coloured by tier; diamonds, the same disease over its atlas’s whole donor table. Right, comparisons with neff of 40 or more, out of all. The axis is linear below 4 and logarithmic above. CMV, cytomegalovirus; COPD, chronic obstructive pulmonary disease. **d**, Microglia of SEA-AD in the released embedding, by stage of Alzheimer disease neuropathological change (Not AD, none), with equal numbers of cells per stage. Coloured, cells with high expression of the 50 genes most raised in Alzheimer disease in MSSM, against the cohort’s own healthy donors (red) or pooled controls (blue). High, above the 95th percentile of cells from donors without pathology. **e**, Share of such cells in each donor by stage. Points, donors; bars, medians; ρ, Spearman correlation between share and stage across donors. Interm., intermediate.

The grading follows two rules (Box 1). Only direct edges count, the sources that hold both affected and healthy donors. A path through another disease adds precision only if source effects are additive, which network meta-analysis calls consistency.^37^ In the lung atlas such paths changed the similarities between diseases (Extended Data Fig. 9a) but added little precision for most connected diseases (Extended Data Fig. 9b). The sources must also agree (ρ above 0.5). Where agreement cannot be tested, at least one source must reach 40 alone. Sources agreed in ileum and brain and less so in lupus blood and lung (Extended Data Fig. 9c).

The design graph also shows where added healthy donors raise precision most (Fig. 4b). For a single disease this is a convex problem,^38^ and adding donors one at a time, each where it helps most (greedy placement), came within 0.4% of the optimum. However many controls are added, the n_eff_ of a source cannot exceed four times its number of affected donors, and most connected lung diseases stayed below 40 after 40 healthy donors were added (Extended Data Fig. 10a). For a disease spread over several sources placement matters. Table 2 lists three design changes and what each identifies.

**Table 2.** | Three design changes and what each identifies.

| **Change** | **What it identifies** | **Cost** | **Current practice** |
|---|---|---|---|
| Healthy donors processed with every disease cohort | The disease effect within the disease's own source | Enough healthy donors for the target precision; n<sub>eff</sub> is at most four times the affected donors | Cohorts are deposited as collected, with controls treated as a shared resource |
| A reference sample run by every contributing laboratory | The technical part of each laboratory's effect, but not differences in cohort composition; under additivity it connects every disease, provided a bridged source holds healthy donors | One sample per laboratory | Each laboratory runs its own samples |
| Two tissue sites or time points per donor, processed together | How the disease effect differs between sites, not the disease effect itself; the source effect cancels within the donor | A second sample from the same donor | Cohorts are small; in the two analysed, this difference was not reproducible (split-half cosine near zero) |

Few comparisons were adequate. In the ten atlases that could be graded, 19 of 36 disease records held at least five patients and five healthy donors in some tissue and cell type, which gave 305 comparisons (Fig. 4c and Supplementary Table 2). Of these, 15 were graded adequate, 249 limited and 41 confounded. The 15 were all in Crohn’s disease, whose sources agree; one estimate of agreement (ρ = 0.83, from 36 source pairs in six of these cell types) applied to all 15. A further 25 reached a direct-edge n_eff_ of 40 but were graded limited. The sources of lupus disagreed (ρ = 0.33 over 16 pairs), mainly because one of the three processing cohorts that hold both groups differed from the other two, which agreed with each other (ρ = 0.77). Those of pulmonary fibrosis could not be shown to agree (ρ = 0.49 over four pairs, all between the same two studies, 95% interval 0.26 to 0.77), and for cytomegalovirus infection agreement could not be tested and no source reached 40 alone. Donors counted over a whole table overstate what it supports. Eight records reach 40 in this way, and four of them reach it in no single cell type, among them chronic kidney disease (77 over the whole table, at most 37 in one cell type). Of the 41 confounded comparisons, 17 are among the 21 for COVID-19 in lung, and 19 have enough patients and healthy sources for calibration.

Where a disease has no healthy donors in its own source, calibration limits how often a difference between sources is called as disease (Fig. 4a). It leaves the data unchanged, measures how much healthy sources of the same tissue and cell type differ from one another, and calls a gene only when the difference between patients and controls is large beside these (neff calibrate). The same contrasts between healthy sources give the null for the non-null fraction π_1_ (Extended Data Fig. 10b). The lung atlas used them to list batch-associated genes,^1^ and a reference-mapping method uses distances between healthy samples as its null.^39^ To count false calls, we treated the healthy donors of sources that do hold them as a pseudo-disease, so that every gene called is false. Across four atlases, the brain cohorts and a blood cohort of the Allen Institute for Immunology (AIFI) held out from the development of the method, the naive Welch’s t-test called a median 3.7% to 47% of genes and the calibrated statistic 0.05% to 3.2%. The calibrated statistic still called up to 30% in one lupus cohort and in two neuronal cell classes of one brain cohort (Extended Data Fig. 10c and Table 1). Calibration also made gene lists more precise. When we planted a known effect in healthy donors, a median 21% to 100% of the calibrated calls were correct across five settings, against 9% to 64% of the naive calls (Supplementary Table 1g). The cost is sensitivity, as the share of planted genes found fell from 28–52% to 8–31%.

No model we tested was a dependable substitute for calibration (Supplementary Table 1f). In 55 comparisons with no disease present, limma and the linear corrections called a median 1.7% to 8.6% of genes, against 0.25% for calibration. A mixed model with source as a random effect came closest. It called 0.31% and found more of the reference genes in patients (4.1% against 2.4%), but in lung it called 5.2% without disease, against 1.6%.

Conventional machine learning found fewer than 1% of the reference genes. Welch’s t-test on scVI-decoded expression called more genes than calibration in all 55 comparisons, whereas scVI’s own test called a median of 0 genes and at the median found none of the reference genes. HPN called 16% of genes in ileum.

Disease biology supported both the comparison within a source and the calibration. Neuropathological stage is assigned by histology and ranks the donors of one cohort without any comparison between sources. When the 83 donors of SEA-AD were scored along contrasts built in MSSM, the score along the within-source reference rose with stage in six of seven cell classes (95% interval above zero), and the score along the pooled-control estimate rose in none (Extended Data Fig. 2c). The share of microglia with high expression of the 50 genes most raised against MSSM’s own healthy donors grew from a median 5% in donors without pathology to 17% at the highest stage, and it rose with stage whether 20, 50, 100 or 200 genes were taken (Spearman ρ 0.53 to 0.60). For the genes most raised against pooled controls it rose significantly only with 50 genes (ρ = 0.38, against −0.19 to 0.07 with 20, 100 or 200; Fig. 4d,e). Among genes that changed with the disease in a second source or with stage, 99% of those called by the reference had the same direction there, against 73% to 81% for the pooled-control estimate (Extended Data Fig. 2d). Calibration shortened the gene lists of four atlases from a median 785–6,519 genes to 109–245. In lupus blood a median 52% of the calibrated list also reached P < 0.01 in the within-source reference of the other half of the patients, and in kidney 25%, 6.4 and 2.4 times the share in a random list (Extended Data Fig. 10d). The lists kept established disease genes, such as interferon-stimulated genes in lupus blood (Extended Data Fig. 10e) and SPP1 in pulmonary fibrosis. How much calibration can keep depends on the size of the disease effect beside the source differences. In lupus blood 14% of genes had an effect larger than the standard deviation between sources, and in lung 1.4% (Extended Data Fig. 10f).

## Discussion

Comparing the patients of one study with the healthy donors of others has become routine in integrated atlases. Such a comparison assumes that the differences between studies are small beside the disease, or can be removed. Across laboratories neither held. The comparison followed the difference between healthy sources more closely than the disease effect, even in brain, where the effect measured within one cohort was reproduced in another. Other uses of atlases as case–control resources depended on source in the same way. Linear corrections removed part of the source difference without recovering the disease, larger control pools did not help, and deep learning recovered part of the disease effect in only some cohorts. Where a source held even three healthy donors of its own, the direct comparison within it agreed with held-out donors better than the comparison with external controls, corrected or not, in 46 of 70 strata. Combining the two added little. The dependence was weaker where the sources were batches within one study and where the effect is large, as for tumours against normal tissue. An atlas supports the comparisons in which patients and healthy donors share a source, and these are few.

A comparison separates a disease from its source only where patients and healthy donors were processed together. Otherwise the source difference is added to the disease effect. Sequencing depth and the genes detected per cell depend on chemistry, on whether cells or nuclei were profiled and on how deeply libraries were sequenced, all of which are set largely by the study and so form part of its source. A comparison within a source shares them between patients and healthy donors, together with whatever went unrecorded. Comparisons between cell types, for which atlases were built, are made within donors and were little affected, provided that the reference cells came from the same donors, which neff markers checks for each cell type or cluster. The same dependence has been seen elsewhere.

Classifiers of patients trained on a blood atlas performed worst on patients from studies held out from training,^40^ and in kidney, disease differential expression depended on which healthy reference tissue was used.^41^ With large batch effects, a batch covariate performs better than tests on corrected data,^42^ but it needs the disease to be linked to healthy donors through batches, and few diseases share a batch with them directly. That the two must be linked through batches follows from the theory of incomplete block designs^20^ and from the conditions under which single-cell experiments can separate batch from biology.^43^

What an atlas supports for each disease can be read from its donor table before any expression is analysed. The design graph gives whether a comparison with healthy donors exists and its effective sample size n_eff_, and these set the tier for each tissue and cell type. Expression enters only to test whether the sources of an adequate comparison agree (Box 1). For a confounded disease, comparisons between healthy sources provide an empirical null, as negative controls do in observational studies,^23,44^ and calibration against it reduced false calls in all six settings, at the cost of most of the genes that a comparison within the source finds. No model took the place of a source’s own healthy donors. Where a source had none, linear models and conventional machine learning recovered little of the disease effect, and scVI recovered part of it in some cohorts but not in others and HPN in only a few strata, and neither controlled false calls reliably. Where a source had a few, scVI added little. A reader who wants to look up a gene or choose a target should use a dataset that holds both groups, and a published comparison against external controls is worth re-checking against the cohort’s own controls. In our tests the largest effects survived such comparisons, whereas genes with moderate effects, established markers among them, were lost or reversed.

The main limitation is that the within-source reference is the disease effect as one source measured it and not a ground truth. When we planted a known effect in healthy donors, A/C matched the true agreement of the pooled-control estimate, relative to that of the reference, to within 0.1 (Supplementary Table 1g), but a planted effect is simpler than a disease.

Diseases without controls of their own remain the open problem. Calibration limits false calls for them but cannot be checked without a reference, indirect paths reach them only if source effects are additive, and a measure that shows, without a reference, how far such a comparison can be trusted is still lacking.

In summary, what these atlases could show about a disease depended on whether its patients and healthy donors came from the same source, not on the number of cells. Where they do, an integrated atlas can serve as a case–control resource, and the donor table shows which comparisons qualify. Where they do not, patients can be compared only with pooled controls from other sources. Such comparisons are exploratory and should be weighed against the differences between healthy donors of different sources. The grading and calibration presented here let users tell the two apart in atlases that already exist. For the many diseases these atlases cannot yet address, healthy donors need to be processed alongside every disease cohort (Table 2). Atlases built this way could become a reference for disease, as atlases already are for cell types.

### Box 1 | Grading a disease comparison from the donor table.

**Step 1. Count.** Grade each disease in one tissue and cell type at a time, because donors counted over the whole table give only an upper limit. Take as the source the finest recorded variable that marks samples processed together, a study or a batch within it. If the only such variable is the clinical group, the comparison cannot be graded. In each source that holds both patients and healthy donors of the same tissue and cell type, the comparison is worth 4 ÷ (1/patients + 1/controls) donors. Add these values over such sources and ignore sources that hold only one group. The sum is n_eff_. Twenty patients and 20 controls give 40, and extra controls never take a source beyond four times its number of patients.

**Step 2. Grade.** Adequate, n_eff_ of 40 or more: the disease is compared with healthy donors of its own sources, with at least the precision of a study of 20 patients and 20 controls. The line is a screen and does not guarantee power for every gene. Limited, n_eff_ above 0 and below 40: the same comparison, with the precision of a small study. A comparison is also graded limited where its sources have not been shown to agree (ρ at or below 0.5), because the result may then not be one disease effect shared by the sources, or where agreement cannot be tested and no single source reaches 40. Confounded, no source holds both groups: the disease cannot be separated from its source, and across laboratories the comparison measures mostly the difference between sources.

**Step 3. Analyse.** Adequate: aggregate cells to donors, fit the source as a covariate, test and report (neff estimate). Limited: analyse in the same way and report with n_eff_, and where sources have not been shown to agree report each source’s result. Confounded: exploratory only. With at least five affected donors, report π_1_ and the calibrated statistic (neff calibrate). Their null comes from contrasts between at least three other healthy sources of the same tissue and cell type, each with five or more healthy donors, which can be added from other datasets. Otherwise, report the design alone. In no tier does a model take the place of healthy donors from the patients’ own source. A generative model can be run as a sensitivity analysis with at least 30 affected donors and five healthy donors processed under the patients’ protocol (neff correct), but what it recovered varied between cohorts and a test on its output does not control false calls.

Medians, with the number of strata or units in brackets. S, sham alignment. A/C, agreement of the pooled-control estimate with the within-source reference relative to the ceiling, over strata with C above 0.2. False calls, fraction of genes called when a source’s own healthy donors in one cell type (a unit) are contrasted with external healthy donors, at P < 0.01 (naive) or |z| > 2.58 (calibrated). It is a share of all genes tested, not a false discovery rate. –, not evaluated or, for A/C in islets, no stratum with C above 0.2. In brain, S and A/C use the four dorsolateral prefrontal cortex datasets, and false calls use Resilience in place of the microglia cohort.

## Methods

### Data

Eleven CELLxGENE datasets totalling 11.47 million cells were downloaded as h5ad files: lung (the Human Lung Cell Atlas (HLCA) extended),^1^ blood (the COVID-19 Multi-omics Blood Atlas (COMBAT),^45^ lupus,^46^ rheumatoid arthritis^47^ and multiple sclerosis^48^), kidney (the Kidney Precision Medicine Project (KPMP)),^49^ heart,^50^ ileum, rectum and blood (IBDverse),^51^ islets,^52^ skin^53^ and artery.^54^ Raw counts were summed^55^ for each donor, cell type, disease and tissue with at least 50 cells, over the 18,810 gene symbols common to all datasets. Within each atlas, genes with counts per million (CPM) above 1 in at least 30% of profiles were kept, and expression was log_2_(CPM + 1). The processing variable we used as the source was the contributing study (lung), processing cohort (lupus), collection route (kidney), chip lot (IBDverse), centre (islets), assay version (heart), pool (rheumatoid arthritis), library (multiple sclerosis), library-preparation batch (skin) or dataset (artery), and donors without one were left out of the design graph. In lupus, 57 of the 261 donors have cells in more than one processing cohort, and each donor was assigned to the cohort of its first cell in the file.

Assigning each donor to the cohort that holds most of its cells gave an A/C of 0.72 and a ρ of 0.42. Leaving the 57 donors out left two comparable cohorts, with an A/C of 0.11 (10 strata) and a ρ of 0.82 (4 pairs), and 6 of 7 comparisons had n_eff_ of 40 or more. Donors were the samples of every single-cell analysis except the cell-level tests of the pooled analyses. All data were public and de-identified, collected under the ethical approval and consent of the original studies, and no further approval was required.

For the corpus, we used the disease labels and donor counts of all 1,635 human datasets in CELLxGENE Discover (Supplementary Table 3), with each dataset as one source. For the bulk analyses, the TCGA–GTEx matrix of the UCSC Xena Toil pipeline^56,57^ was used as distributed. For each cancer type with at least 20 TCGA solid-tissue-normal samples, we took one sample per patient in each group and the GTEx tissue that GEPIA pairs with it. Two cohorts with their own controls, idiopathic pulmonary fibrosis lung (GSE150910)^58^ and active tuberculosis blood (GSE107994),^59^ were compared with GTEx on log_2_(CPM + 1), with the globin genes removed from both sides in blood. SFTPC and MMP7 were checked in a second fibrosis cohort (GSE134692).^60^

### Pooled-control estimate and its reference

An eligible stratum was a tissue, cell type, disease and source with at least five affected and five healthy donors, and at least five healthy donors of the same tissue and cell type in other sources. Donor sets were split at random into disjoint parts 50 times. In one split, with D_1_ and D_2_ halves of the affected donors, H_1_ and H_2_ halves of the source’s healthy donors, E_1_ and E_2_ halves of the external healthy donors, and m(·) the mean expression vector of a set of donors, the within-source references r_1_ and r_2_, the pooled-control estimate p and the sham contrast s are

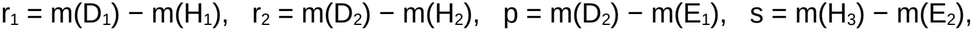

and the ceiling C, the agreement A and the sham alignment S are

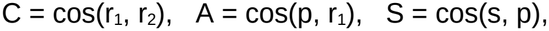

with cos(u, v) = u·v/(‖u‖ ‖v‖) over all genes. For S, the source’s healthy donors were divided into thirds H_1_, H_2_ and H_3_ in a separate set of 50 splits, so that none entered both a reference and the sham contrast. In each stratum A, C and S are medians over splits and A/C is the ratio of the medians of A and C; summaries are medians over strata, with A/C given for strata with C > 0.2. Strata of one source share donors. Two references r_a_ and r_b_ of one disease from different sources were compared by ρ = cos(r_a_, r_b_)/√(C_a_ C_b_). Corrections were scored by the paired change in A. π_1_ is Storey’s estimate^24^ at λ = 0.5 from two-sided Welch’s t-tests^61^ between donors.

The similarity of the disease effects of two cell types was the cosine between one effect from half of the donors and the other from the other half, divided by the geometric mean of their own half-to-half cosines, as the median over 100 splits. For batches within a study, the batches of IBDverse, lupus and KPMP that hold both affected and healthy donors were divided into two sets. Nested estimates compared the affected donors of one set with half of the healthy donors of the other, the sham contrast used the remaining healthy halves, and crossed halves split the donors of every batch.

Six CELLxGENE datasets with Alzheimer disease or dementia^62–66^ were processed as above and summed into seven cell classes. Their healthy donors are those that each dataset labels normal, without neuropathological screening. The comparisons in dorsolateral prefrontal cortex use four datasets, each as one source: PsychAD MSSM, PsychAD RADC (from the Rush Alzheimer’s Disease Center), SEA-AD and a microglia cohort (1,038 donor records).

Two multi-region cohorts, Rexach and Resilience, enter the region analysis, and Resilience also the evaluation of calibration. The cohorts are not fully independent. The microglia cohort came from the same laboratory and brain banks as the two PsychAD cohorts, and donors shared with it cannot be excluded from the deposited metadata. Resilience drew part of its donors from the Mount Sinai Brain Bank. References were compared between cohorts where both ceilings were above 0.5. The seven classes were excitatory and inhibitory neurons, astrocytes, oligodendrocytes, oligodendrocyte precursor cells (OPC), microglia with myeloid cells, and vascular cells. Fig. 1c shows 150,000 of the 4.1 million cells of MSSM. The disease-by-region interaction of Table 2 was the difference between two regions within affected donors minus that within healthy donors of the same cohort.

To test whether age and sex explain the source difference, the healthy donors of a source were weighted to the sex and age bands of the external healthy donors, and the size of the source difference, estimated from disjoint donor halves, was compared before and after weighting and with permuted weights. Ethnicity (lupus blood) and smoking (lung) were added in the same way. In a second analysis, age and sex effects estimated within each source were multiplied by the source’s difference from the external donors in mean age and fraction of women.

### Batch corrections

The seven pipelines of Supplementary Table 1a were limma-voom,^67^ edgeR quasi-likelihood^68,69^ and DESeq2^70^ in R, and limma-voom, limma-trend, a negative-binomial model (statsmodels^71^) and pydeseq2^72^ in Python, each run on the 2,000 most expressed genes without a source term.

Control-gene corrections used ridge regression across the other healthy sources to predict a source’s effect on every gene from its effect on the control genes, and subtracted the prediction. The control genes were about 100 housekeeping genes, or the 500, 1,000 or 2,000 genes with the smallest disease effects in the other atlases. RUV^73,74^ regressed out two or five factors estimated from 500 empirical control genes. Subspace projection removed the first min(10, m − 1) singular vectors of the effects of the other m sources. The random-effects fit shrank the effect of the disease source, with the variance ratio fixed from the healthy sources.

In the brain benchmark, PsychAD MSSM and SEA-AD were evaluated in turn. The training set held the affected donors of the evaluated cohort and the healthy donors of the other dorsolateral prefrontal cortex datasets, with at most 150 cells per donor and cell class and 120 affected donors. The cohort’s own healthy donors were withheld. We ran scVI with and without dataset as the batch (scvi-tools 1.5.1,^75^ two seeds), scANVI,^26^ Harmony,^27^ MrVI,^28^ CellANOVA^29^ and a model that confines the source effect to an additive shift in the output layer, and for Fig. 2f ComBat (scanpy 1.12.4)^13,76^ and Crescendo (v1.0)^77^ on all genes.

Expression was decoded under each training dataset in turn, averaged, and aggregated per donor and class. A and S were computed on 20 halvings of the donors shared by all methods. A gain is the median over cell classes of the paired differences, with a 95% interval from a bootstrap over classes and halvings. As a positive control, half of the cohort’s own healthy donors were returned to training and the other half used for evaluation. The benchmark was repeated without RADC, which the consortium of MSSM also processed (the strict pool), and with MSSM cut to 30, 60 and 120 affected donors. For Fig. 2f, 90,000 cells were embedded by UMAP^78^ (30 neighbours, minimum distance 0.3) from 30 principal components of 3,000 highly variable genes. The integration LISI^27^ (perplexity 30) was computed in the same spaces with MSSM and the other cohorts as its two labels. It is 1 without mixing and 1.8 with full mixing at the proportions drawn.

To measure what a source’s own healthy donors are worth, the donors of each source were split into an input fold and a scoring fold, which then exchanged roles, and all eligible cells were used. The direct contrast was the difference in mean donor pseudobulk between the affected and healthy donors of the input fold. For the decoded contrasts, scVI was trained on the input fold’s affected donors and the external healthy donors, and the source’s healthy donors were decoded but not used in training. The mixture summed the direct contrast, the decoded contrast against the source’s healthy donors and the decoded contrast against external healthy donors, each scaled to unit length, with weights of 0.45, 0.45 and 0.10 chosen in earlier runs on the same cohorts. A was the cosine with the pseudobulk contrast of the scoring fold. The 70 strata are those with at least three healthy donors in every input fold, and they share donors.

The healthy-profile network (HPN) predicts, gene by gene, the gap between the mean of a source’s own healthy donors and that of external healthy donors, from 19 features of the affected and external healthy donors. It has two hidden layers of 48 and 24 units, was trained on strata of other tissues that hold both groups in one source, and averages two seeds. To add external healthy donors to a source’s own, the two healthy means were averaged with weights inverse to their variances, that of the external mean including the variance between sources and raised where the two means disagreed.

### Design graph

The pseudobulk expression of gene g in donor i was modelled as y_ig_ = β_d(i),g_ + γ_s(i),g_ + ε_ig_, with d(i) the donor’s disease (healthy as one level) and s(i) its source. The bipartite graph of diseases and sources has a Laplacian L with the number of donors at each node on the diagonal and −n_d,s_ off the diagonal. For a disease d connected to the healthy node h, R_eff_ = L^+^_dd_ + L^+^_hh_ − 2L^+^_dh_, with L^+^ the Moore–Penrose pseudo-inverse, and n_eff_ = 4/R_eff_. Where the two are not connected, n_eff_ = 0. With independent donor errors of variance σ_g_², the least-squares contrast has variance σ_g_²R_eff_.^20,79^ For one source with n_1_ affected and n_0_ healthy donors, n_eff_ = 4(1/n_1_ + 1/n_0_)^−^¹, the effective sample size used to weight case–control genetic association studies.^80^ The direct-edge n_eff_ counts only the sources that hold both groups, 4Σ_s_(1/n_d,s_ + 1/n_h,s_)^−^¹.

Each disease was graded in each tissue and cell type by its direct-edge n_eff_, limited between 0 and 40 and confounded at 0 (Box 1). Donors with at least 50 cells of the type were counted, and a comparison was graded if it held at least five affected and five healthy donors over all sources. n_eff_ assumes independent donors with the same error variance. A comparison at 40 or more was graded adequate if its sources agreed (ρ above 0.5) or, where agreement could not be tested, if one source reached 40 alone. Otherwise it was graded limited. Agreement was tested where two sources each held five affected and five healthy donors in a cell type and both references had ceilings above 0.2. For each pair ρ was computed between halves of the two references, the numerator and both ceilings as medians over 50 splits, and in lung the lung and lung-parenchyma labels were pooled. For each disease in an atlas, the neff software calculated the median ρ across all such pairs. This median had to exceed 0.5. The tiers and Supplementary Table 2 use ρ from 4,000 splits; over ten seeds it stayed on the same side of 0.5 for every disease. A lower ρ can arise from source effects that are not additive, from differences between the cohorts, or from too few pairs. Where no pair was eligible, agreement is reported as untested. Where no recorded column gave the source apart from the clinical group, the source was taken from the original study or the disease was left ungraded (Supplementary Table 2). Stages recorded as separate labels were graded as separate diseases. Where external controls have to be chosen, we recommend healthy donors processed under the disease cohort’s protocol, matched on consortium, chemistry and tissue handling, and treat sources that share a brain bank or consortium as related.

The neff software carries out these steps from a donor table or the obs table of an h5ad file. neff check reports the n_eff_, the number of sources and the tier set by the design, for each disease and for each tissue and cell type. neff estimate gives the contrast with the source as a covariate and neff calibrate the calibrated statistic, both with the final tier after the test of agreement, and neff markers the comparison of cell types within donors. neff evaluate scores a correction as in the brain benchmark, and neff correct runs the generative model.

### Pooled analyses and bulk compendia

For the cell-level test, cell numbers and per-gene sums and sums of squares of ln(counts per 10,000 + 1) were accumulated from the raw counts of the lung atlas, from which Welch’s t-test between any two groups of cells follows. The pooled test compared all cells of a disease with all healthy cells of the same cell type. The sham contrast compared the healthy cells of the disease’s main source with those of the other sources. Tests within the source, on cells or on donors, used the main source only. q values are Benjamini–Hochberg.^81^ Precision was measured against a donor-level reference from half of the main source’s affected donors, whose cells were removed from the pooled test. The main source’s healthy donors enter both. For the similarity map, the pooled healthy mean was subtracted from the mean of each disease, and each healthy source was added as a pseudo-disease. The same tests were run in kidney cortex, lupus blood and ileum.

For the disease classifiers, profiles were reduced to at most 20 principal components fitted on the training donors, followed by logistic regression with balanced class weights. Disease classifiers were tested by five-fold splits of donors and by leaving out one source at a time. In the nested experiment, a classifier trained on the affected donors of one source and the healthy donors of all others scored that source’s own healthy donors. Source identity was predicted among healthy donors of sources with at least five of them, by logistic regression with balanced class weights in up to five-fold cross-validation, on principal components fitted once to all of these donors, with the sum of squared class frequencies as chance.

In the bulk compendia, 50 random halvings gave the reference (tumour minus adjacent normal, or patients minus the cohort’s own controls), the pooled-control estimate (tumour or patients minus GTEx) and the sham contrast (adjacent normal or the cohort’s own controls minus GTEx), and genes were called by Welch’s t-test at Benjamini–Hochberg q < 0.01 and | log_2_FC| > 1.

For comparisons within and between donors, a unit was a source with at least six affected donors of one disease and six healthy donors, and with at least six healthy donors in other sources. The size of an effect was the mean over autosomal genes of the product of two estimates from disjoint halves of the donors, averaged over 20 splits, so that donor sampling does not add to it. Within a cell type, the effect was the disease contrast in the source, and the source difference was that between its healthy donors and those of other sources.

Between two cell types, each donor contributed the difference between its two profiles. The effect was the mean of these differences in the source’s healthy donors, and the source difference was the change in this mean between the source and the others. For a disease effect in one cell type against another, the mean was compared between the affected and healthy donors of the source. The part of the source difference common to two cell types was 2⟨s_A_, s_B_⟩/(|s_A_|² + |s_B_|²), with s the source difference in each. To test a reference from other sources, one cell type was taken from the source’s healthy donors and the other from those of other sources, and the 100 genes with the largest absolute difference were compared with those from the same donors. As a baseline, the two cell types were taken from different halves of the source’s donors (50 draws).

For independent evidence, the supported genes of a source were those associated with the disease at P < 0.01 in another source’s within-source reference, in the Spearman correlation of expression with neuropathological stage across SEA-AD donors, or in an independent atlas of interstitial lung disease^82^ without the donors it shares with the lung atlas. Calls were the genes at P < 0.01 for the within-source reference or for the pooled-control estimate, whose external controls excluded the source of the evidence, and we report the fraction of calls with the supported direction. For the scores along a contrast, each SEA-AD donor was projected over all genes on contrasts built in MSSM without SEA-AD among the external controls, and the score was correlated with stage (Spearman, bootstrap intervals over donors).

To count contradictions between cohorts, each source’s disease effect was estimated against its own healthy donors in every stratum of brain and of lung fibrosis where at least two sources held five patients and five healthy donors. For each pair of sources we counted the genes at P < 0.01 in both and, among them, those of opposite sign. The external donors of each cohort include the healthy donors of the other, which by itself opposes the two estimates, so the count with external controls used one pool of healthy donors from third sources for both cohorts.

In MSSM microglia, the 50 genes with the largest Welch’s t among those raised at P < 0.01 were taken from the within-source reference and from the pooled-control estimate (external controls without SEA-AD). Each SEA-AD nucleus was scored by the summed counts of a set per 10,000 counts, and was high above the 95th percentile of nuclei from donors without neuropathological change. The share of high nuclei per donor (at least 50 nuclei) was correlated with stage, and the same was done with the 20, 100 and 200 genes with the largest t.

### Calibration and the graph estimator

The null was built for each tissue and cell type with at least three healthy sources of five or more donors outside the evaluated source. Each healthy source was contrasted with the pool of the others, which gives a null distribution of π_1_ and, for each gene, the standard deviation τ_g_ of the source effects. Its square was shrunk toward the median across genes with four prior degrees of freedom, τ_g_² ← (4 median(τ²) + (K − 1)τ_g_²)/(K + 3) for K healthy sources, because K can be as small as three. The calibrated statistic is z_g_ = β̂_g_/√(se_g_² + τ_g_²), with se from the Welch variance. This adapts empirical calibration against negative controls,^23,83^ with contrasts between healthy sources as the negative controls and the systematic error taken to have mean zero. With τ_g_ from few sources, z has heavier tails than a normal variable, so the false-call rate at |z| > 2.58 is the one measured in Extended Data Fig. 10c. neff calibrate removes every source that holds the disease from the null, and the evaluation removed the evaluated source.

The calibration was developed on the strata of lung, kidney, lupus blood and ileum with C above 0.2 and three external healthy sources. Precision was the fraction of called genes that reached P < 0.01, with either sign, in the within-source reference, built from the half of the affected donors not used for the calls. Precision against a known truth came from effects planted in healthy donors. False calls were the genes called when the source’s own healthy donors took the place of its affected donors. The calibrated statistic was compared with the naive Welch’s t-test, an empirical null fitted to its z-scores (as in locfdr),^84^ the linear corrections and a variant that estimates the prior (as in limma’s fitFDist).^85^ Validation used the AIFI cohort^86^ (CELLxGENE collection 60a2676d), with processing batch as the source and cytomegalovirus serostatus as the contrast (135 seropositive donors against 99 labelled healthy). Its donors and batches are disjoint from those of the rheumatoid arthritis atlas.

Brain formed a separate set from four datasets (PsychAD MSSM and RADC, SEA-AD and Resilience), each source evaluated against a null from the other three. For MSSM these include a cohort of its consortium and one from its brain bank.

To compare models with calibration, every method was given the same donors, genes and cells (at most 100 per donor and cell type), in the units of lung, kidney, lupus blood and ileum of Table 1 and in strata with disease. Donors were compared by the test of each linear or mixed model, or by Welch’s t-test on corrected or decoded expression, and scVI also by its own test. Ridge regression, a random forest, gradient boosting and HPN were trained on other tissues and calibrated with the τ_g_ of their own estimates. Reference genes were those called at P < 0.01 in the within-source comparison of the other half of the patients.

To plant effects, half of the healthy donors of a source took the place of patients and the other half were its controls, in combinations of cell type and source with at least 18 such donors and three other sources of five or more. Changes were planted in 10% of genes by binomial thinning of the counts, with sizes drawn from the within-source effects of Crohn’s disease and Alzheimer disease and scaled to the ceiling C of each setting. A call was correct if the gene had been planted and the sign agreed (at least 100 draws).

For the graph estimate in each lung tissue and cell type, groups of at least three donors per disease and source were kept and the two-way model was fitted by least squares, β̂ = (X^T^X)^+^X^T^Y, with X the disease and negated source indicators, so that X^T^X is the graph Laplacian. A contrast e = 1_d_ − 1_h_ has the estimate e^T^β̂ and the variance σ_g_²e^T^L^+^e. Fig. 3b, Extended Data Fig. 9b and the values for a whole donor table (Fig. 4c and Supplementary Table 2) count donors from the metadata. Fig. 4b, Extended Data Fig. 5a and the values for a tissue and cell type count donors with a pseudobulk profile. To check n_eff_, the donors of each disease and source were resampled 200 times, and the variance of the refitted contrast was compared with σ_g_²R_eff_. In greedy placement, healthy donors were added one at a time to the source where n_eff_ rose most.

### Software and tools

Analyses were run in Python 3.12.14 with NumPy 2.5.4, SciPy 1.18.1, pandas 3.0.6, scikit-learn 1.9.1, statsmodels 0.15.0, AnnData 0.13.4, Scanpy 1.12.4, scvi-tools 1.5.1 with PyTorch 2.14.0, harmonypy 2.0.2, CellANOVA 0.1.0, PyDESeq2 0.5.4 and umap-learn 0.5.12, and in R 4.6.1 with limma 3.68.5, edgeR 4.10.5, DESeq2 1.52.0 and Crescendo 1.0. Figures were drawn with Matplotlib 3.11.2. We used the neff software (version 1.0.0) to construct design graphs and calculate *n*_eff_. We used Codex (OpenAI) and DeepSeek to review code and suggest improvements, and to recommend language edits to the manuscript text. All LLM-assisted code was reviewed, tested and validated by the authors, and all suggested text edits were reviewed and edited by the authors. The authors take full responsibility for the content of the manuscript.

## Data availability

All data analysed here are publicly available. The single-cell atlases, the brain cohorts, the independent blood cohort and the corpus were obtained from CELLxGENE Discover, and the bulk data from the UCSC Xena TCGA–GTEx matrix and the Gene Expression Omnibus (GEO). Dataset identifiers, accession numbers and version information, where applicable, are provided in Supplementary Table 3.

## Code availability

The source code for neff and accompanying analysis are available at https://github.com/yyb2020/neff. The software is available as both Python and R packages.

## Author contributions

Y.-B.Y., Y.-F.C., H.G. and R.-R.H. conceived and designed the study. Y.-B.Y., L.W. and J.-C.F. collected and curated the data, wrote the analysis code, performed the analyses and developed neff, with contributions from J.-L.T. W.-Y.S., S.-H.O., Y.-F.L., Y.B. and O.J.L. contributed to the study design and interpretation of the results. Y.-F.C., H.G. and R.-R.H. supervised the study. Y.-B.Y., L.W. and J.-C.F. wrote the manuscript together with Y.-F.C., H.G. and R.-R.H. All authors discussed the results and commented on the manuscript.

## Additional information

Supplementary Information is available for this paper.

Correspondence and requests for materials should be addressed to Yun-Feng Cao, Hao Gao or Rong-Rong He.

## Figure legends

**Extended Data Fig. 1.**
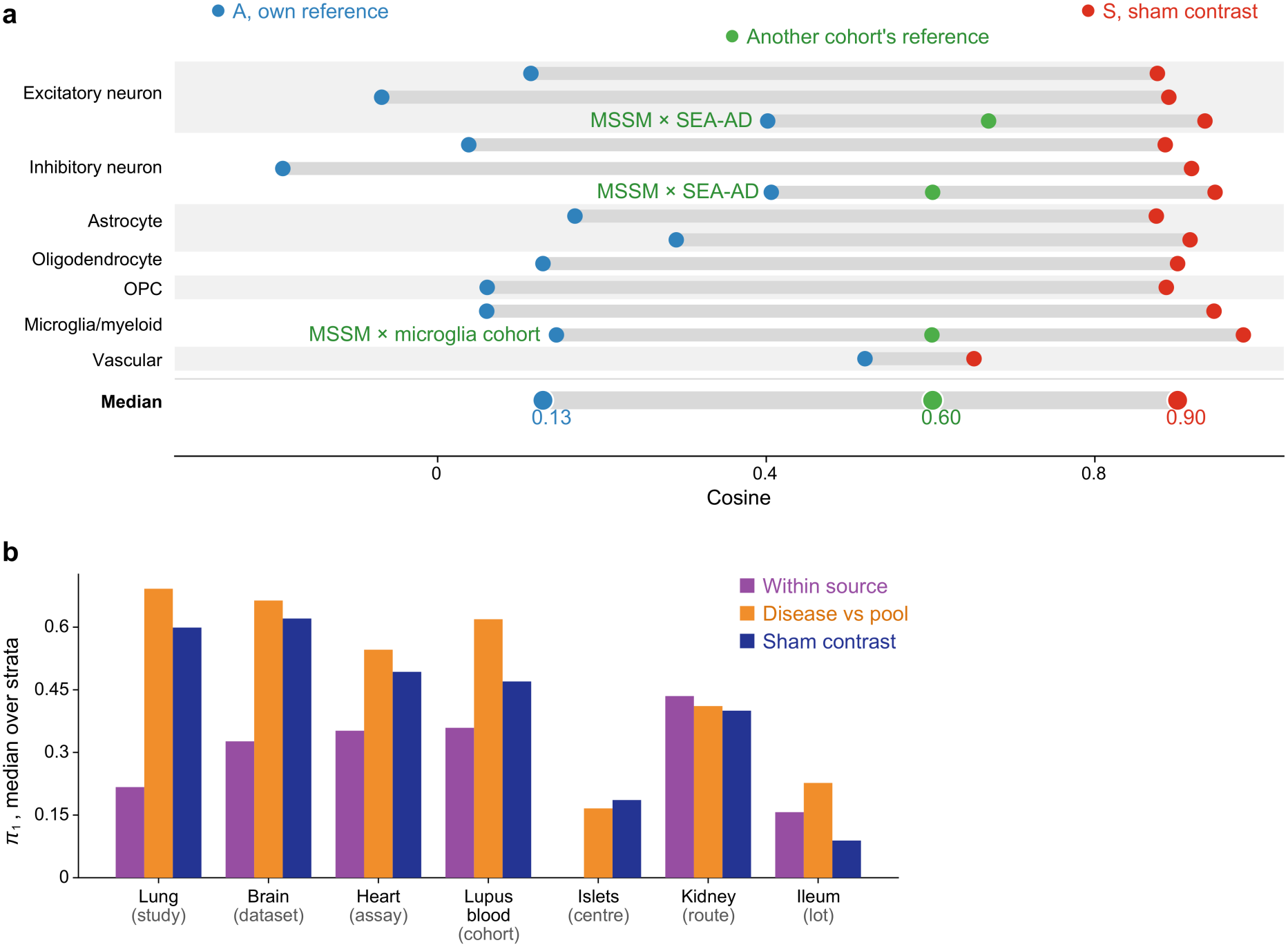
| Brain strata and π1 by batch type. **a**, Brain strata with C above 0.5: cosine of each cohort’s pooled-control estimate with its own reference and with the sham contrast, and between the references of two cohorts. The first row of each cell class is MSSM; a second row, where present, is SEA-AD, or the microglia cohort for microglia/myeloid. Cosines are not corrected for the noise of the references. **b**, Median π1 over strata for the disease within source, the disease against all external healthy donors and the sham contrast. The within-source value is zero in islets.

**Extended Data Fig. 2.**
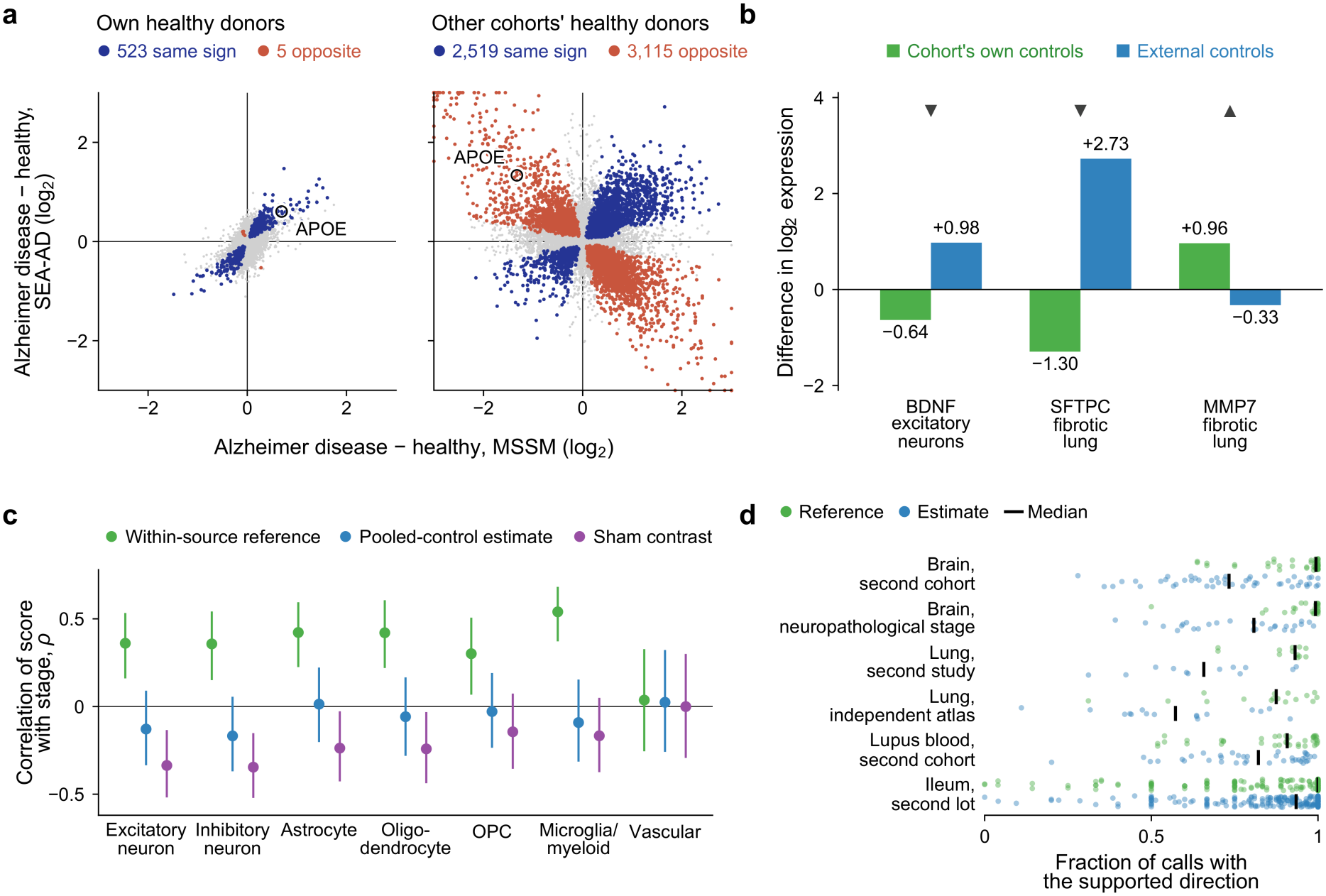
| Independent evidence. **a**, Disease effect of each gene in microglia of MSSM and SEA-AD, against each cohort’s own healthy donors (left) and the healthy donors of the other cohorts (right). Coloured, P < 0.01 in both cohorts; circle, APOE; values beyond ±3 are drawn at the frame. On the right, the external donors of each cohort include the healthy donors of the other, which by itself gives the two estimates opposite signs (3,115 genes; 441 with one shared pool from third sources). **b**, Difference in log2 expression of three genes against the cohort’s own controls and against external controls (pooled healthy donors for BDNF, GTEx lung for SFTPC and MMP7). Triangles, the direction in independent evidence. **c**, Spearman correlation between the stage of Alzheimer disease neuropathological change of SEA-AD donors and their score along three contrasts built in MSSM. Lines, 95% intervals. **d**, Fraction of calls with the direction supported by independent evidence, for the within-source reference and the pooled-control estimate. Points, combinations of cell type, discovery source and evidence.

**Extended Data Fig. 3.**
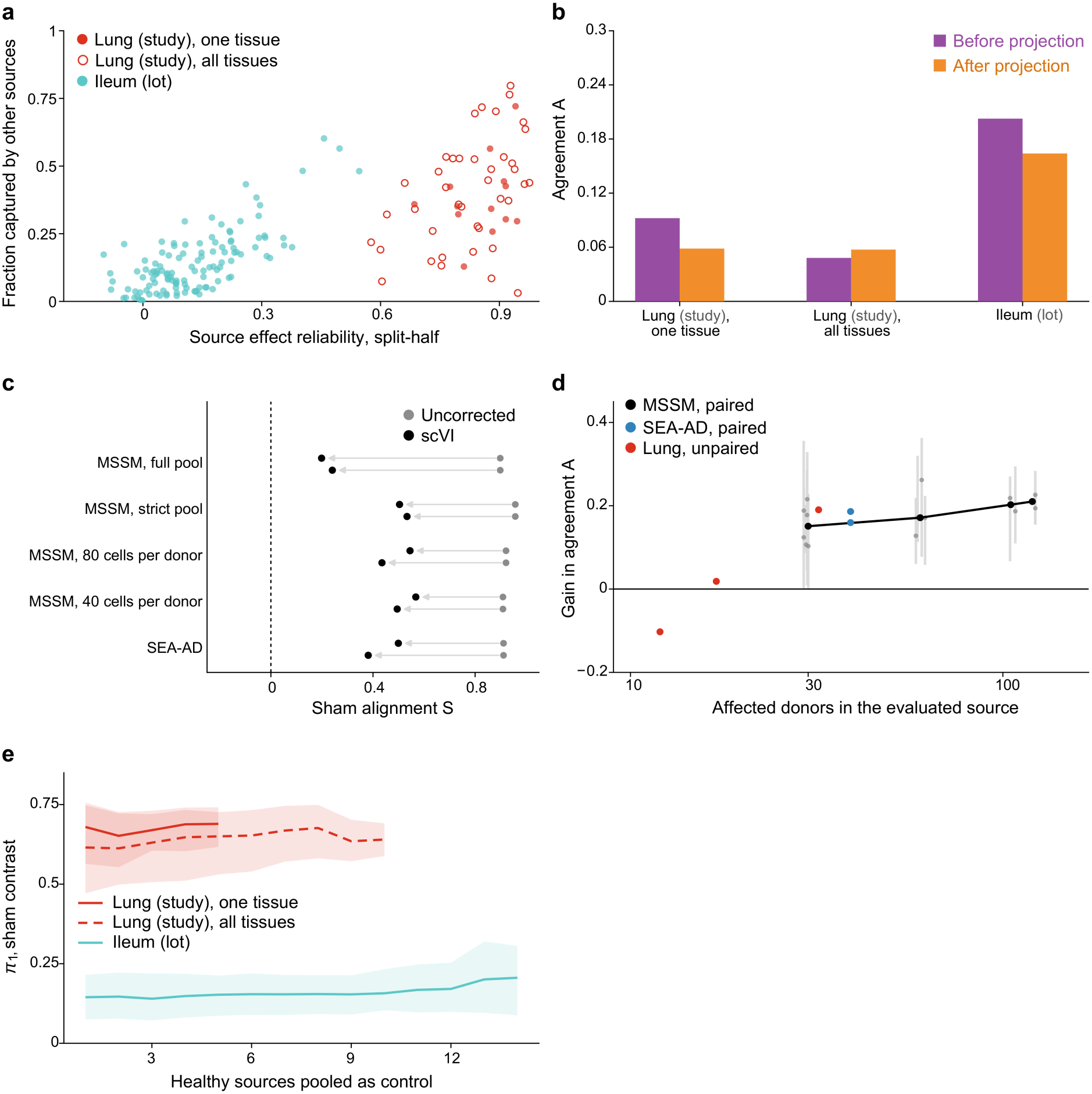
| Source effects, the generative model in the brain benchmark and larger control pools. **a**, Fraction of each source effect within up to 10 dimensions of the other sources’ effects, against its split-half reliability. **b**, A before and after the same subspace is projected out of the pooled-control estimate and the reference, medians over strata. **c**, S before and after correction by scVI, with the cohort’s own healthy donors withheld; rows as in Fig. 2e, one arrow per seed. **d**, Gain in A against the number of affected donors in the evaluated source. MSSM is scored against one fixed MSSM reference (grey, single draws and seeds with 95% intervals; black, medians) and SEA-AD against its own. Red, fibrosis and COPD in the Kaminski study and fibrosis in the Banovich study, unpaired. **e**, π1 of a sham contrast against the number of healthy sources pooled as control. Lines, medians; bands, interquartile ranges.

**Extended Data Fig. 4.**
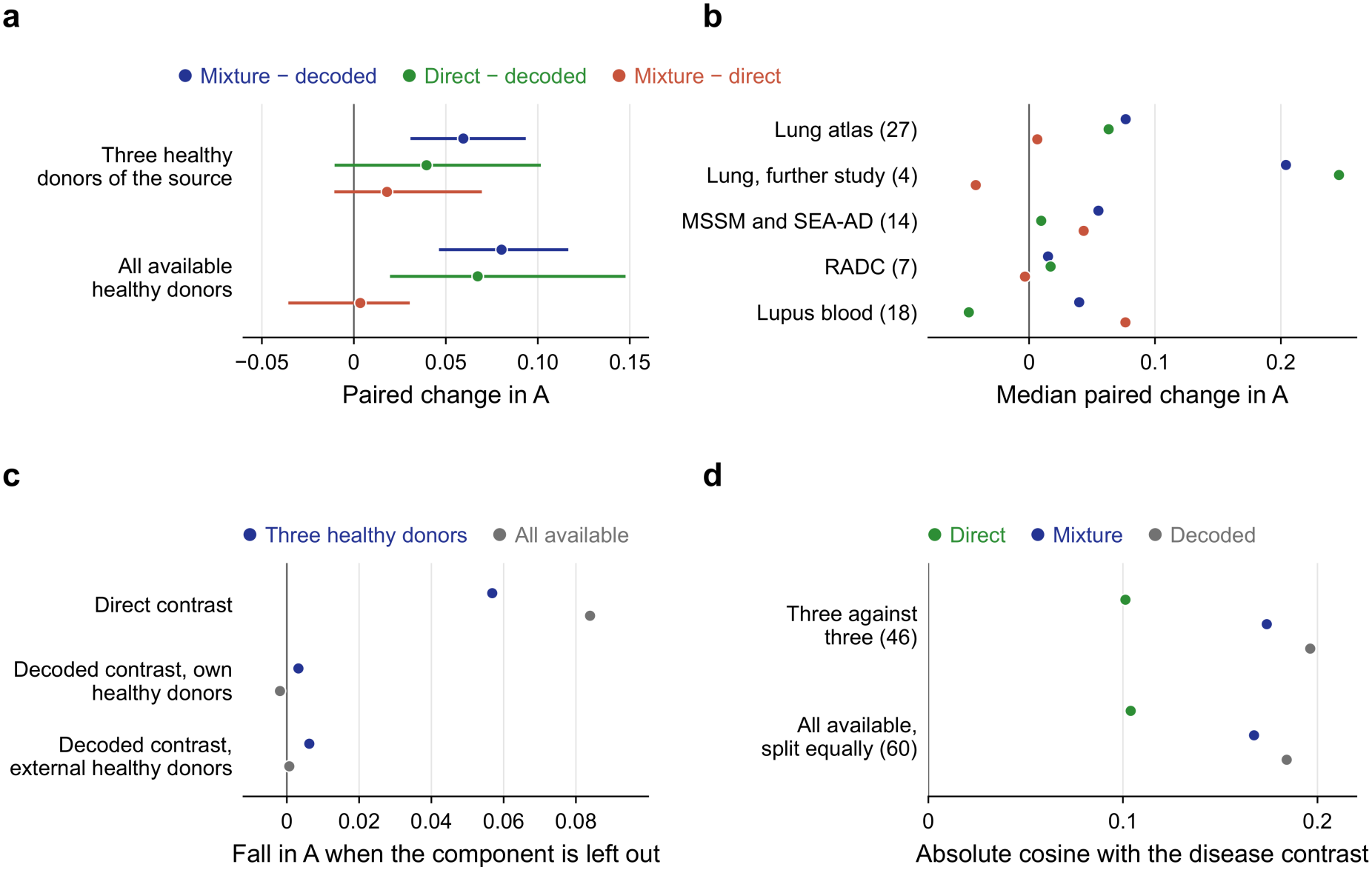
| Estimates of the disease effect with healthy donors of the same source. Estimates are scored by their agreement A with the within-source contrast of held-out donors. Direct, the contrast of donor pseudobulk; decoded, the same comparison after scVI decoding; mixture, both with a decoded contrast against external healthy donors (weights 0.45, 0.45 and 0.10). **a**, Paired differences in A across 70 strata, with three healthy donors of the source per cell type in the input or all available. Points, medians; lines, interquartile ranges. **b**, Median paired differences with three healthy donors, by cohort group; colours as in **a**. Lung, further study, two processing sites of a study outside the atlas.^82^ **c**, Median fall in A when one component is left out of the mixture, the other two keeping their ratio. **d**, Median absolute cosine between a contrast of two groups of healthy donors of one source, where no disease effect exists, and the disease contrast of held-out donors. A larger value means more variation along the disease contrast. Numbers in brackets, strata, which share donors and are not independent.

**Extended Data Fig. 5.**
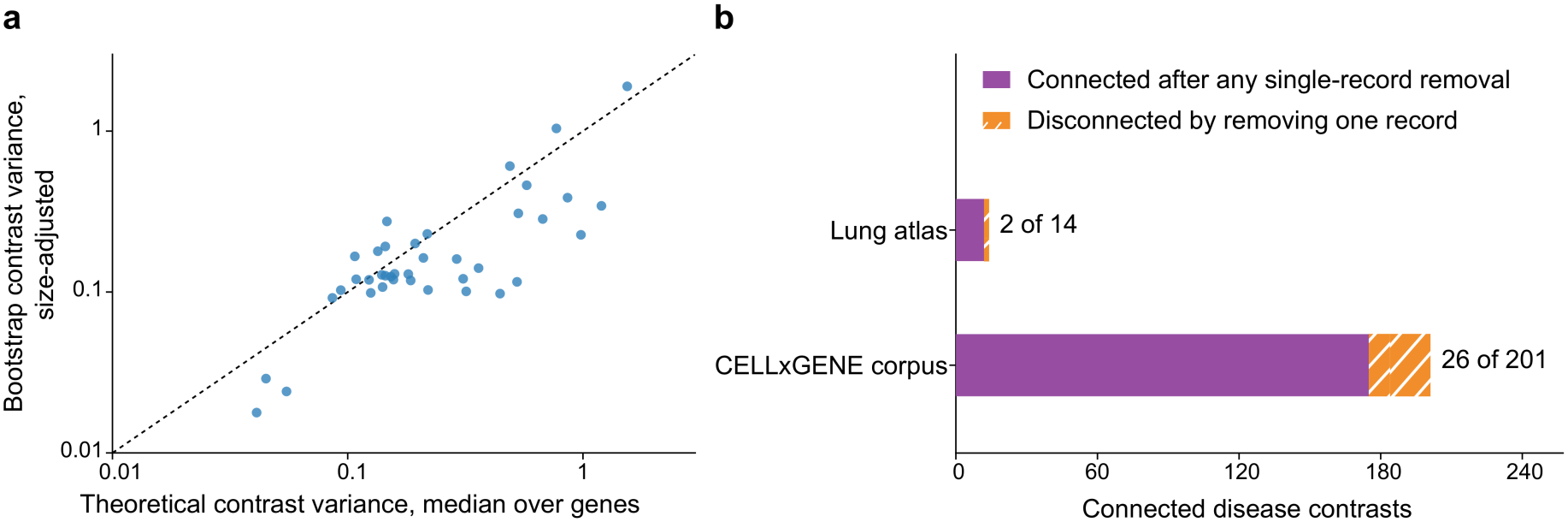
| Precision of the design graph and design limits in the corpus. **a**, Bootstrap variance of the fitted contrast against the theoretical variance σ²Reff, medians over genes, for 39 connected lung disease contrasts. Dashed line, identity. **b**, Connected disease contrasts in the lung atlas and the corpus, by whether the removal of a single donor record disconnects them.

**Extended Data Fig. 6.**
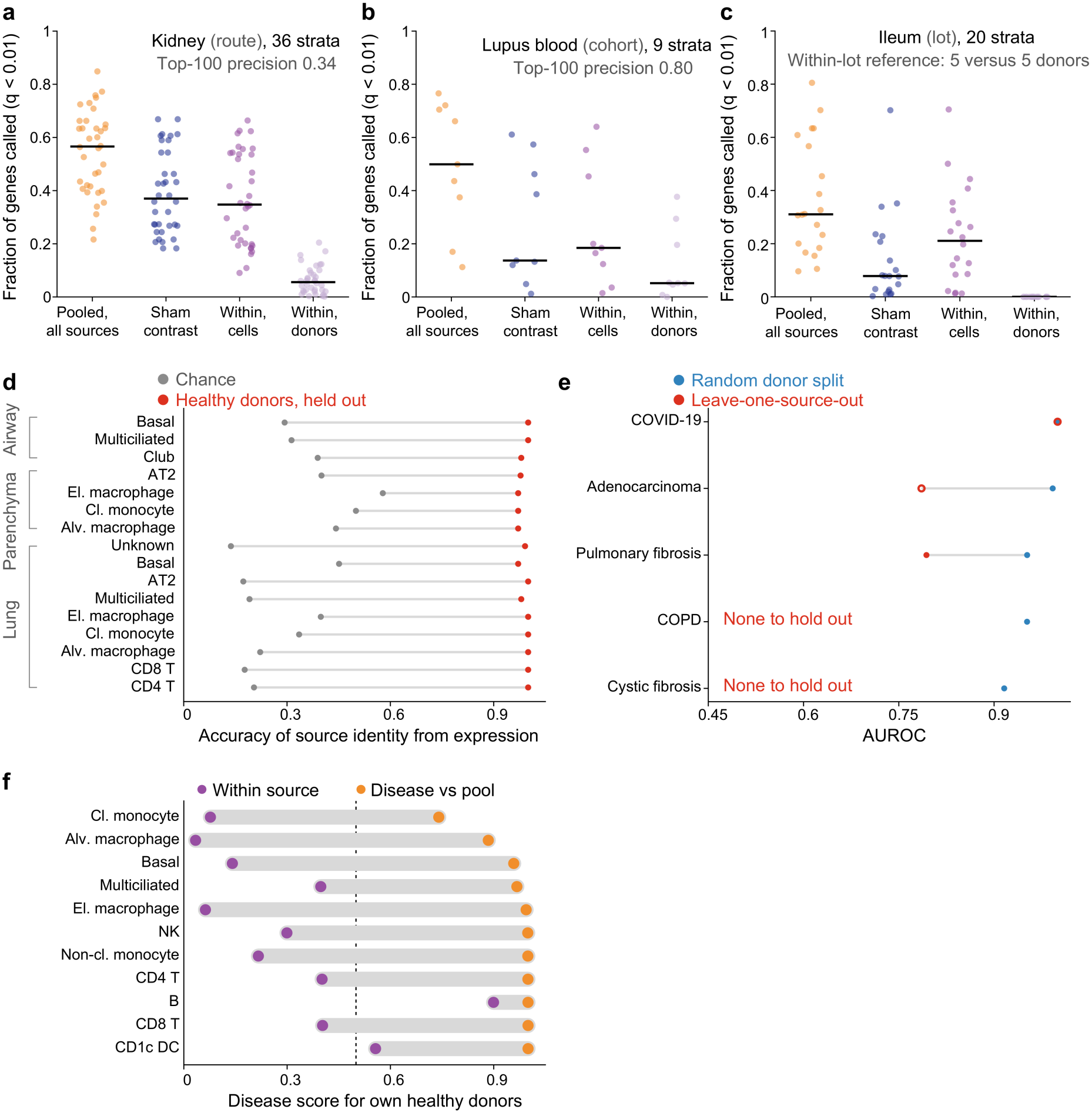
| The pooled cell-level test in three further batch types and what an atlas-trained classifier learns. **a**, **b**, **c**, The tests of Fig. 3f in kidney cortex (a), lupus blood (b) and ileum (c). Points, strata; bars, medians. Top-100 precision, the median fraction of the pooled test’s top 100 genes confirmed by a donor-level within-source reference (P < 0.01, same sign). **d**, Accuracy of predicting a healthy donor’s source from expression in 16 tissue–cell-type combinations, against chance. Unknown, unannotated cells. **e**, Area under the receiver operating characteristic curve (AUROC) for five lung diseases under random donor splits and leave-one-source-out, medians over cell types. Hollow markers, a single held-out source with folds too small to be informative. **f**, Disease score given to a source’s own healthy donors by a classifier trained within the source or against external controls, median over COPD and pulmonary fibrosis (Kaminski study) and cystic fibrosis (Gomperts study). AT2, alveolar type 2; alv., alveolar; cl., classical; el., elicited; NK, natural killer; DC, dendritic cell.

**Extended Data Fig. 7.**
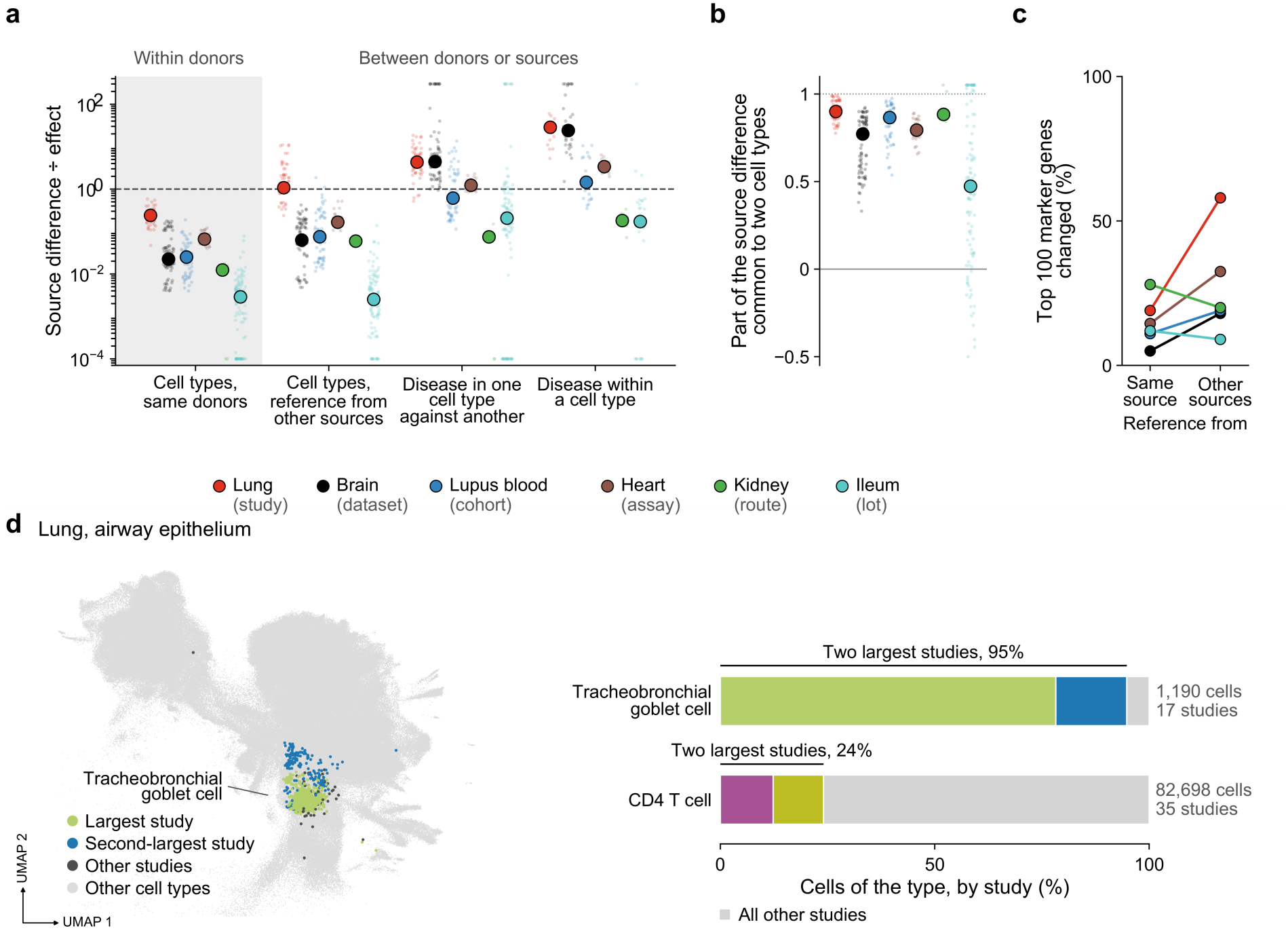
| Comparisons within and between donors. **a**, Source difference relative to the size of the effect in four kinds of comparison. Small points, units; large points, atlas medians; values beyond the axis are drawn at its edge. **b**, Part of the source difference common to two cell types; points as in **a**. **c**, Top 100 marker genes changed when the reference cell type came from other donors of the same source or from other sources, medians over pairs of cell types. **d**, Tracheobronchial goblet cells in the released embedding of the airway epithelium of the lung atlas, coloured by contributing study, and the share of each study among the cells of the type, with CD4-positive T cells for comparison.

**Extended Data Fig. 8.**
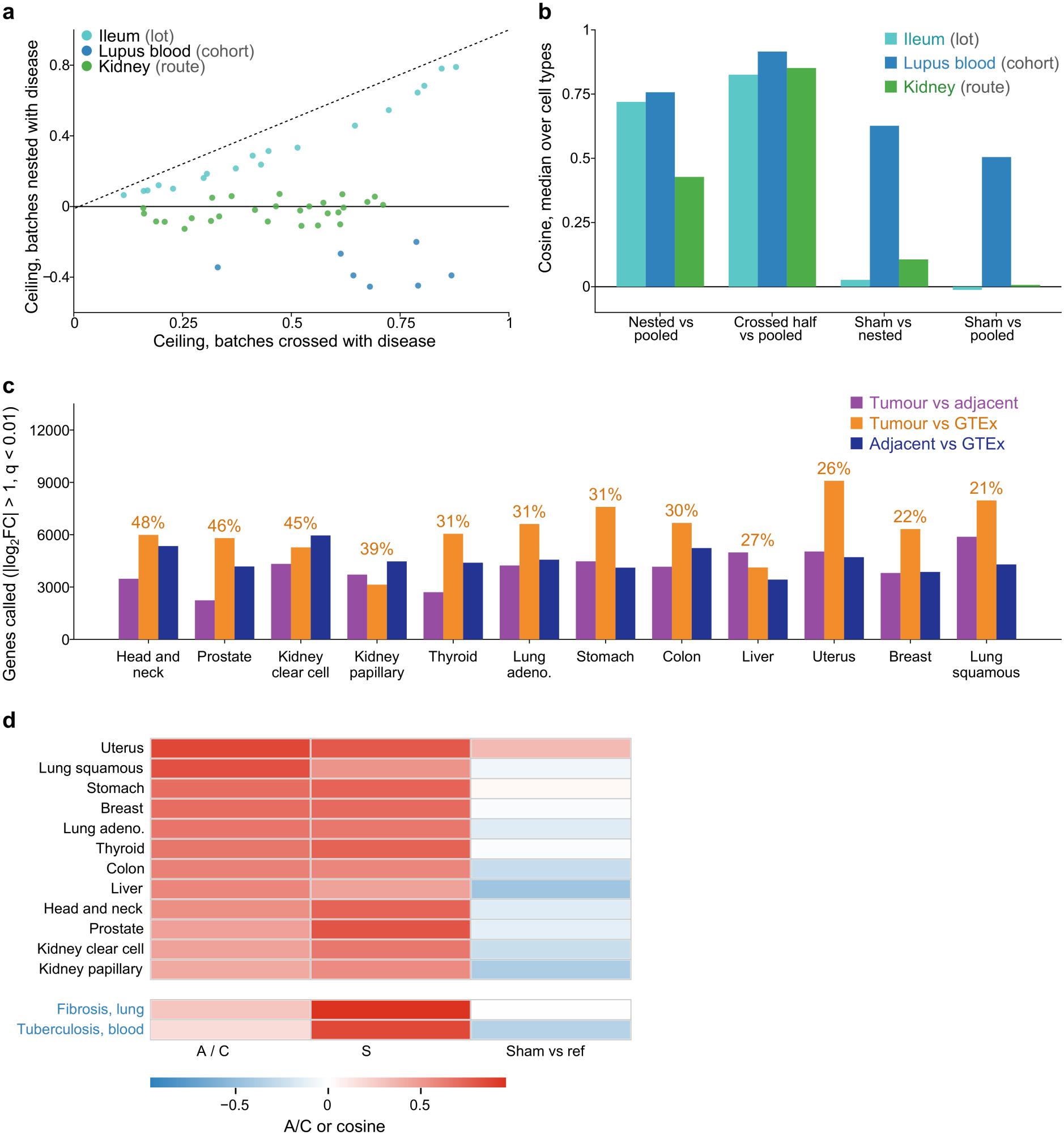
| Batches nested with disease within one study and bulk compendia. **a**, Split-half ceiling of the within-study disease contrast in three atlases with a recorded processing batch, with halves crossed with batch (x) or drawn from disjoint batch sets (y). Points, cell types; dashed line, equality. **b**, Agreement of the batch-nested contrast and of a crossed half with the pooled within-study contrast, and alignment of the within-study sham contrast with the nested and the pooled contrast, medians over cell types. **c**, Genes called per cancer type for tumour against adjacent normal, tumour against GTEx and adjacent normal against GTEx. Labels, the fraction of tumour-versus-GTEx calls absent from the within-TCGA reference (tumour against adjacent normal, P < 0.01, same sign). **d**, A/C against GTEx, S, and the cosine of the sham contrast with the within-cohort reference, for 12 TCGA cancer types and two non-tumour cohorts (blue). The sham contrast is adjacent normal, or the cohort’s own controls, against GTEx.

**Extended Data Fig. 9.**
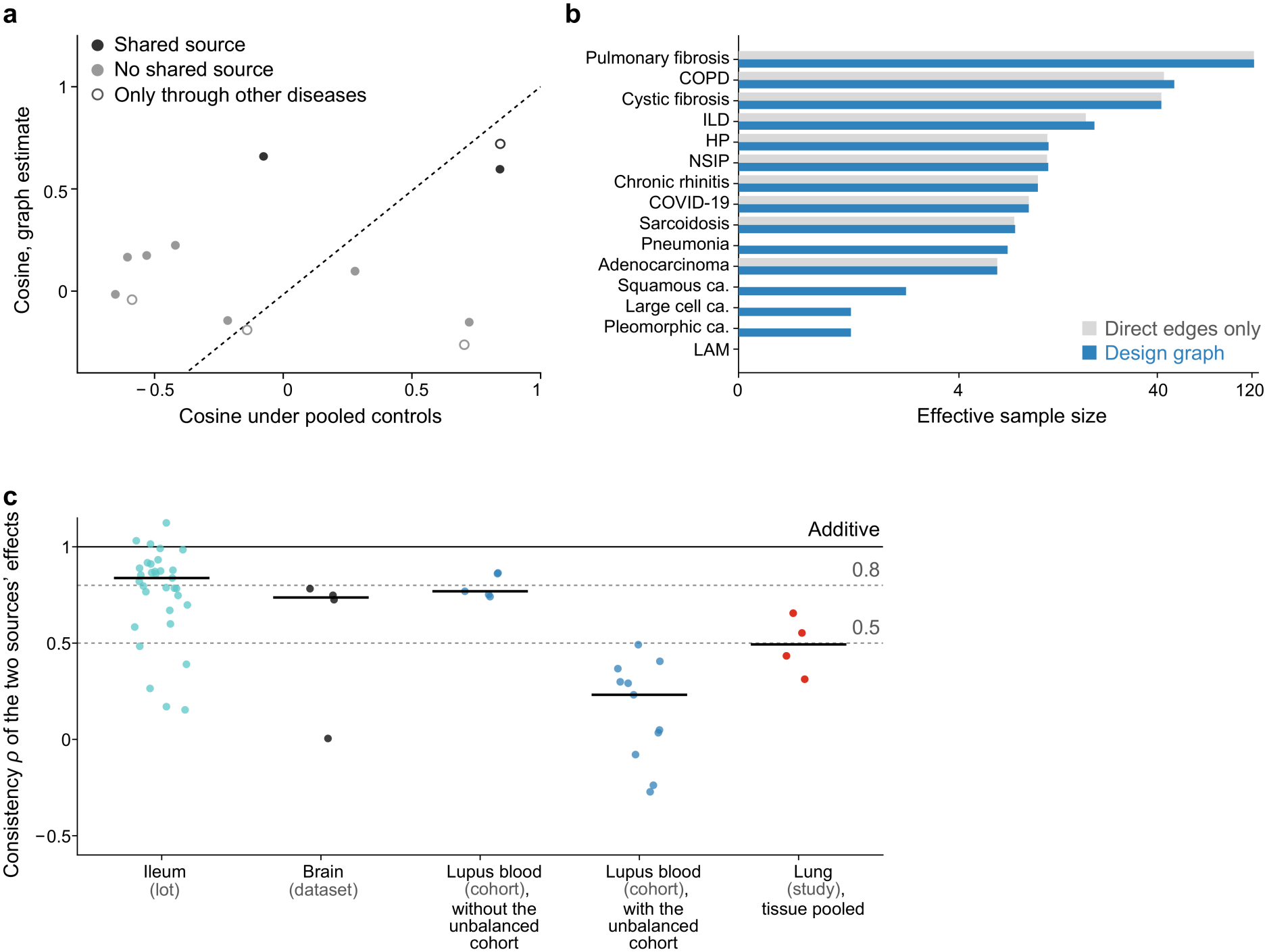
| The graph estimate in lung and additivity of source effects. **a**, Similarity between lung diseases from the design-graph estimate against that under pooled controls. Points, disease pairs; open circles, pairs involving pneumonia, which is estimated only through other diseases; dashed line, identity. **b**, neff of each lung disease from direct edges only and from the whole design graph. The axis is linear below 4 and logarithmic above; LAM has 0 under both; abbreviations as in Fig. 3b. **c**, Consistency ρ of the disease effects that two sources estimate in the same tissue and cell type, both with C above 0.2. Points, source pairs in one cell type (35, 4, 5, 11 and 4, from left to right); bars, medians. The unbalanced lupus cohort has up to 108 patients against 12 healthy donors per cell type.

**Extended Data Fig. 10.**
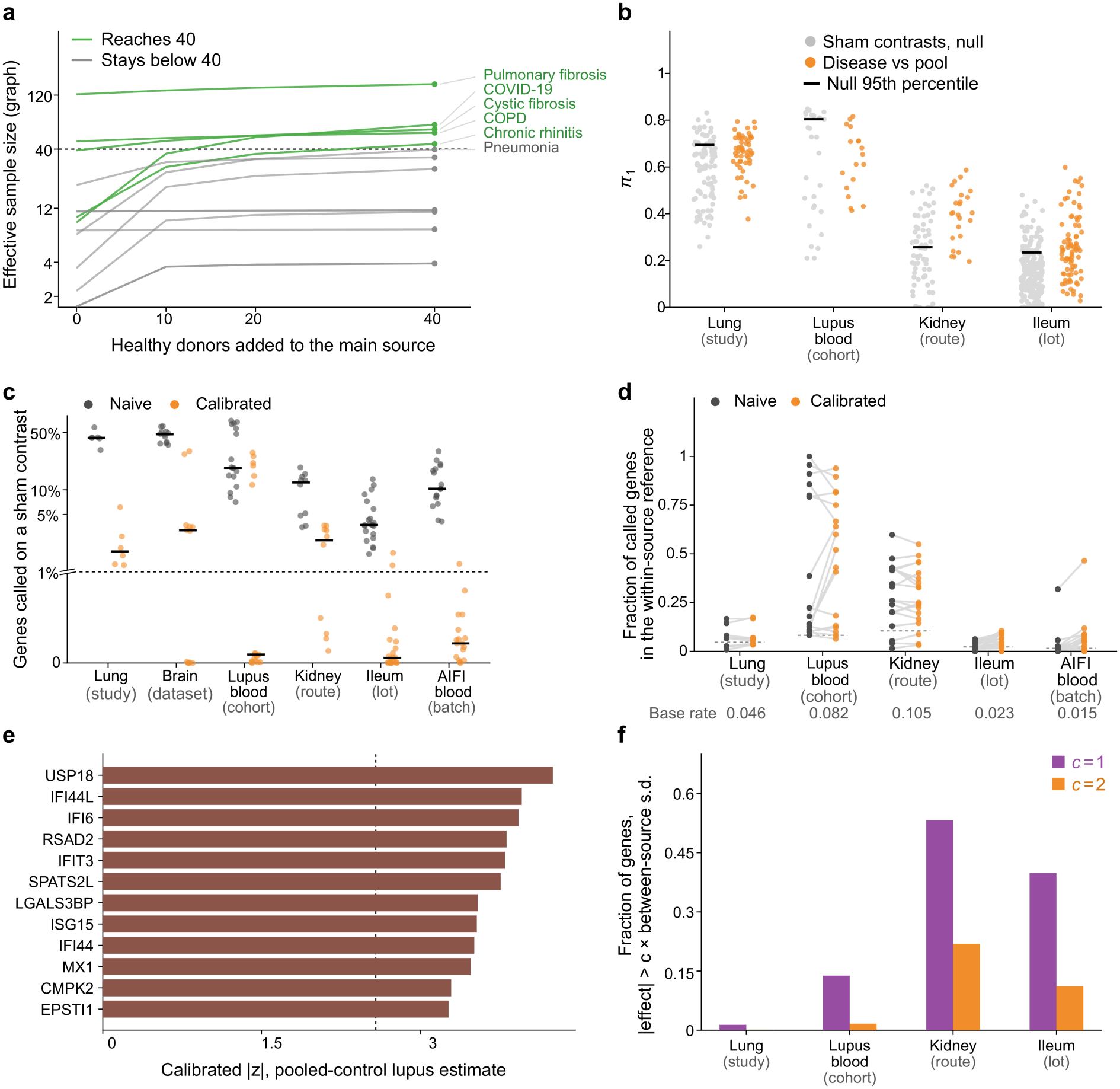
| Adding healthy donors in lung and calibration. **a**, neff of the 14 connected lung diseases after adding 10, 20 or 40 healthy donors to the main contributing source of each. **b**, π1 of sham contrasts (the null) and of the disease against pooled controls in four atlases. Points, contrasts; bars, median over strata of each stratum’s null 95th percentile. **c**, Fraction of genes called when a source’s healthy donors are contrasted with external healthy donors, so that every call would falsely attribute a difference to disease, by the naive test (P < 0.01) and the calibrated statistic (|z| > 2.58). Points, a source’s healthy donors in one cell type; bars, medians; the axis is linear below 1%. **d**, Precision against a within-source reference (P < 0.01, either sign) from held-out affected donors, for the calibrated list and the naive ranking cut to its length, strata with C above 0.2. Lines join each stratum; dashed lines, median base rate. **e**, Lupus genes ranked by the calibrated statistic of the pooled-control estimate, medians over cell types. Dashed line, |z| = 2.58. **f**, Fraction of genes whose absolute within-source effect exceeds one and two between-source standard deviations.

