## Supplementary Tables 1-3 for "Design limits on disease inference from integrated expression atlases"

### Supplementary Table 1 | Batch corrections compared

A, agreement of the estimate with the within-source reference; S, sham alignment. Changes are medians of paired differences, with the number of strata higher in brackets.

#### a | Standard pseudobulk pipelines without the source term

A/C of each pipeline and of the difference in mean $\log_2(\mathrm{CPM} + 1)$ on the same halves (50, or fewer for DESeq2, 5 in lung and 3 in brain, and pydeseq2, 10), medians over 22 strata in lung and 23 to 26 in brain.

| Pipeline | Lung, difference of means | Lung, pipeline | Brain, difference of means | Brain, pipeline |
| --- | --- | --- | --- | --- |
| limma-voom (R) | 0.397 | 0.372 | 0.315 | 0.341 |
| edgeR quasi-likelihood (R) | 0.397 | 0.340 | 0.315 | 0.347 |
| DESeq2 (R) | 0.427 | 0.436 | 0.416 | 0.372 |
| limma-voom (Python) | 0.397 | 0.332 | 0.315 | 0.212 |
| limma-trend (Python) | 0.397 | 0.381 | 0.315 | 0.318 |
| Negative-binomial GLM (Python) | 0.397 | 0.423 | 0.315 | 0.391 |
| pydeseq2 (Python) | 0.378 | 0.341 | 0.472 | 0.379 |

#### b | Cell-level methods in the brain benchmark

The cohort's own healthy donors were withheld from training, or half of them returned (positive control). The strict pool leaves out the donors processed by MSSM's consortium. Medians over cell classes, one training seed unless stated. Paired gains use the same 20 halvings; –, scored unpaired. Uncorrected values differ slightly between rows that were scored in separate runs. Output-shift model, source effect confined to an additive shift in the output layer. Protocol-covariate decoder, scVI without a batch key, with the sequencing depth, number of detected genes and ribosomal fraction of cells as covariates.

| Cohort | Method | A, uncorrected | A, corrected | Paired gain in A (95% interval) | S, uncorrected | S, corrected |
| --- | --- | --- | --- | --- | --- | --- |
| MSSM | scVI, batch key | 0.13 | 0.37 | 0.19 (−0.01 to 0.33) | 0.90 | 0.20 |
| MSSM | scVI, batch key, second seed | 0.13 | 0.35 | 0.20 (0.05 to 0.32) | 0.90 | 0.24 |
| MSSM | scVI, batch key, positive control | 0.08 | 0.50 | 0.40 (0.15 to 0.47) | 0.87 | −0.13 |
| MSSM | scVI, no batch key | 0.13 | 0.16 | – | 0.89 | 0.94 |
| MSSM | scANVI | 0.13 | 0.36 | – | 0.89 | 0.16 |
| MSSM | Harmony (3,000 variable genes) | 0.05 | 0.07 | – | 0.89 | 0.49 |
| MSSM | ComBat (all genes) | 0.13 | −0.02 | −0.15 (−0.25 to −0.09) | 0.90 | 0.94 |
| MSSM | Harmony with Crescendo (all genes) | 0.13 | 0.09 | −0.02 (−0.05 to 0.02) | 0.90 | 0.85 |
| MSSM | Output-shift model | 0.13 | 0.33 | – | 0.89 | 0.61 |
| SEA-AD | scVI, batch key | 0.25 | 0.43 | 0.16 (0.03 to 0.28) | 0.91 | 0.50 |
| SEA-AD | scVI, batch key, second seed | 0.25 | 0.46 | 0.19 (0.05 to 0.30) | 0.91 | 0.38 |
| SEA-AD | scVI, batch key, positive control | 0.21 | 0.33 | 0.12 (0.03 to 0.22) | 0.89 | 0.49 |
| SEA-AD | scVI, no batch key | 0.24 | 0.27 | – | 0.91 | 0.96 |
| SEA-AD | scANVI | 0.24 | 0.38 | – | 0.91 | 0.40 |
| SEA-AD | Harmony (3,000 variable genes) | 0.10 | 0.05 | – | 0.91 | 0.66 |
| MSSM, strict pool | scVI, batch key | 0.09 | 0.19 | 0.09 (−0.02 to 0.15) | 0.96 | 0.50 |
| MSSM, strict pool | scVI, batch key, positive control | 0.05 | 0.32 | 0.29 (0.16 to 0.36) | 0.94 | 0.35 |
| MSSM, strict pool | Output-shift model, one shift per source | 0.09 | 0.13 | – | 0.95 | 0.82 |
| MSSM, strict pool | Output-shift model, one shift per source and class | 0.09 | 0.20 | – | 0.95 | 0.62 |
| MSSM, strict pool | MrVI | 0.09 | 0.06 | – | 0.95 | 0.87 |
| MSSM, strict pool | CellANOVA (3,000 variable genes) | 0.04 | 0.09 | – | 0.96 | 0.35 |
| MSSM, strict pool | Protocol-covariate decoder | 0.09 | 0.18 | – | 0.95 | 0.58 |
| MSSM, strict pool | Protocol-covariate decoder, covariates also encoded | 0.09 | 0.23 | – | 0.95 | 0.64 |

### Supplementary Table 1 | Batch corrections compared (continued)

#### c | A few healthy donors of the source against external healthy donors, 70 strata

Direct, decoded and mixture as in Extended Data Fig. 4. Own donors, the direct contrast with three healthy donors of the source per cell type.

| Cohort group | Strata | A, external, uncorrected | A, external, scVI | A, three own donors | Own − external, uncorrected | Own − external, scVI | Direct − decoded, three donors | Mixture − direct, three donors | Mixture − direct, all donors |
| --- | --- | --- | --- | --- | --- | --- | --- | --- | --- |
| All | 70 | 0.109 | 0.122 | 0.244 | +0.062 (46) | +0.073 (46) | +0.040 (49) | +0.018 (43) | +0.004 (39) |
| Lung atlas, three studies | 27 | 0.085 | 0.094 | 0.217 | +0.125 (22) | +0.096 (22) | +0.063 | +0.007 | −0.001 |
| Lung, two sites of a further study | 4 | 0.419 | 0.292 | 0.538 | +0.059 (3) | +0.201 (4) | +0.246 | −0.042 | −0.045 |
| Brain, MSSM and SEA-AD | 14 | 0.152 | 0.277 | 0.311 | +0.113 (11) | +0.022 (8) | +0.010 | +0.043 | +0.010 |
| Brain, RADC | 7 | 0.038 | 0.099 | −0.029 | −0.103 (0) | −0.127 (2) | +0.017 | −0.003 | −0.003 |
| Lupus blood, three processing cohorts | 18 | 0.228 | 0.202 | 0.263 | +0.032 (10) | +0.074 (10) | −0.048 | +0.077 | +0.041 |

#### d | Adding external healthy donors to the source's own, 37 strata

Change in A when external donors are added to one, three or five of the source's own. In lupus blood, A rose in all six strata of one processing cohort and fell in all six of the other.

| Tissue | Strata | A, external only | A, three own donors | Change, one own donor | Change, three own donors | Change, five own donors |
| --- | --- | --- | --- | --- | --- | --- |
| All | 37 | 0.115 | 0.358 | +0.026 (21) | +0.007 (25) | +0.007 (22) |
| Ileum | 12 | 0.433 | 0.316 | +0.156 (11) | +0.072 (12) | +0.039 (10) |
| Lung | 8 | 0.056 | 0.323 | −0.038 (1) | −0.020 (3) | −0.009 (3) |
| Brain | 5 | 0.082 | 0.267 | +0.026 (3) | +0.001 (4) | +0.001 (3) |
| Lupus blood | 12 | 0.149 | 0.413 | +0.007 (6) | +0.005 (6) | −0.002 (6) |

#### e | The healthy-profile network (HPN) against scVI, 17 strata

No healthy donors of the evaluated source were used, and at most 40 cells per donor and cell type. Each fold held 5 to 12 affected donors, fewer than the 30 that Box 1 asks for before a generative model is run. HPN was developed with these strata in view, so the comparison is not an independent test.

| Tissue | Strata | A, uncorrected | A, scVI | A, HPN | HPN − scVI | HPN − uncorrected | scVI − uncorrected |
| --- | --- | --- | --- | --- | --- | --- | --- |
| All | 17 | 0.132 | 0.162 | 0.181 | +0.067 (13) | −0.033 (4) | −0.076 (4) |
| Ileum | 12 | 0.318 | 0.195 | 0.259 | +0.105 (10) | −0.029 (3) | −0.127 (1) |
| Lung | 5 | 0.019 | −0.014 | −0.012 | +0.016 (3) | −0.043 (1) | +0.011 (3) |

### Supplementary Table 1 | Batch corrections compared (continued)

#### f | Genes called by each method

Medians over the 55 comparisons without disease of Table 1 (the source's own healthy donors against external healthy donors) and 57 strata with disease, with at most 100 cells per donor and cell type, so values differ from Table 1. t-test at $P < 0.01$, or $|z| > 2.58$ for the calibrated statistic, ridge regression, random forest, gradient boosting and HPN. Called with disease, confirmed if the within-source comparison of the other half of the patients gave the gene at $P < 0.01$ with the same sign. The t-test on scVI-decoded expression called more genes than calibration in all 55 comparisons without disease.

| Method | Without disease, all | Lung | Kidney | Lupus blood | Ileum | With disease | Of these, confirmed | Reference genes found | A |
| --- | --- | --- | --- | --- | --- | --- | --- | --- | --- |
| Uncorrected | 7.8% | 39% | 12% | 12% | 3.8% | 13% | 8.5% | 17% | 0.36 |
| Calibrated statistic | 0.25% | 1.6% | 1.9% | 0.19% | 0.04% | 1.2% | 13% | 2.4% | 0.36 |
| Mixed model, source as random effect | 0.31% | 5.2% | 1.4% | 0.71% | 0 | 1.5% | 14% | 4.1% | 0.36 |
| Mixed model, degrees of freedom by sources | 0 | 0.64% | 0 | 0 | 0 | 0 | – | 0 | 0.36 |
| limma | 2.3% | 33% | 5.7% | 1.7% | 2.0% | 9.2% | 11% | 17% | 0.36 |
| RUV, 2 factors | 2.5% | 11% | 3.0% | 1.8% | 1.9% | 4.0% | 12% | 7.4% | 0.27 |
| RUV, 5 factors | 1.7% | 7.7% | 1.9% | 1.9% | 1.4% | 3.3% | 11% | 4.9% | 0.21 |
| Subspace projection | 4.2% | 32% | 9.1% | 9.7% | 3.0% | 13% | 9.8% | 17% | 0.32 |
| Housekeeping genes | 4.3% | 32% | 5.9% | 9.1% | 2.2% | 13% | 6.6% | 17% | 0.27 |
| Stable genes | 4.6% | 34% | 9.8% | 12% | 2.6% | 13% | 9.4% | 16% | 0.27 |
| ComBat | 8.6% | 32% | 14% | 8.9% | 2.0% | 18% | 1.4% | 3.2% | −0.27 |
| scVI, t-test on decoded expression | 11% | 52% | 11% | 21% | 2.4% | 12% | 6.1% | 13% | 0.23 |
| scVI's own test | 0 | 0.03% | 0 | 0 | 0 | 0 | – | 0 | – |
| Ridge regression | 0.13% | 1.5% | 0.07% | 0.02% | 0.61% | 0.12% | 6.6% | 0.20% | 0.23 |
| Random forest | 0.09% | 0.61% | 0.95% | 0.08% | 0 | 0.53% | 7.5% | 0.64% | 0.28 |
| Gradient boosting | 0.10% | 1.5% | 1.0% | 0.09% | 0.01% | 0.60% | 10% | 0.91% | 0.27 |
| HPN | 1.0% | 1.1% | 1.1% | 0.16% | 16% | 0.77% | 8.1% | 0.82% | 0.26 |

#### g | A known effect planted in 10% of genes of healthy donors

Medians over combinations of cell type and source, at $P < 0.01$, or $|z| > 2.58$ for the calibrated statistic. Correct, calls that were planted, with the same sign. Found, planted genes that were called. Within source, the comparison with the source's own healthy donors. With lists cut to equal length, calibration had 2.3 percentage points more correct calls than the t-test (95% interval 0.6 to 4.6) and about as many as limma, so its gain in precision comes from where it draws the line.

| Setting | Combinations (sources) | Correct, t-test | Correct, mixed model | Correct, calibrated | Correct, within source | Found, t-test | Found, mixed model | Found, calibrated | Found, within source |
| --- | --- | --- | --- | --- | --- | --- | --- | --- | --- |
| Lung | 7 (3) | 9% | 13% | 21% | 82% | 38% | 19% | 9% | 24% |
| Brain | 15 (3) | 13% | 22% | 100% | 88% | 49% | 19% | 8% | 41% |
| Lupus blood | 12 (2) | 10% | 24% | 58% | 86% | 51% | 35% | 24% | 39% |
| Kidney | 9 (1) | 64% | 99% | 99.7% | 92% | 52% | 39% | 31% | 46% |
| Ileum | 9 (3) | 50% | 98% | 98% | 78% | 28% | 18% | 15% | 21% |

A/C against the truth, one combination of cell type and source per setting. True ratio, cosine of the pooled-control estimate with the planted effect over that of the reference.

| Setting | C | A/C | True ratio |
| --- | --- | --- | --- |
| Lung | 0.23 | 0.30 | 0.29 |
| Brain | 0.42 | 0.37 | 0.34 |
| Lupus blood | 0.41 | 0.66 | 0.66 |
| Kidney | 0.53 | 0.98 | 0.95 |
| Ileum (effect doubled) | 0.37 | 1.20 | 1.16 |

### Supplementary Table 2 | Design tiers of the diseases in the eleven atlases

Tiers follow Box 1 and are given for each comparison, one disease in one tissue and cell type with at least five affected and five healthy donors. A disease without such a comparison is listed with 0. n_eff counts only the sources that hold both groups, in any number. Over the whole donor table it takes all tissues and cell types together and is an upper limit. n_eff per comparison counts donors with at least 50 cells of the type. Agreement of sources: ρ, consistency between sources with five donors on each side, from 4,000 random splits; one source, only one holds both groups; untested, too few donors or ceilings too low to compare; –, not applicable. Comparisons that reach 40 are graded limited where the sources disagree or were not shown to agree, or where agreement could not be tested and no single source reaches 40. Donor counts are those with a recorded source. Two diseases joined by 'and' were recorded for the same donors.

| Atlas | Disease | Affected donors | Healthy donors | Sources with the disease (with healthy donors) | n_eff, whole donor table | Comparisons | Adequate / limited / confounded | n_eff per comparison, median (highest) | Agreement of sources | Note |
|---|---|---|---|---|---|---|---|---|---|---|
| Artery | Atherosclerosis | 73 | 0 | 12 (0) | 0.0 | 0 | – | – | – | |
| Blood, COVID-19 | COVID-19 | 102 | 10 | 6 | – | – | – | – | – | The only batch variable is the clinical group |
| Blood, COVID-19 | Influenza | 12 | 10 | 1 | – | – | – | – | – | The only batch variable is the clinical group |
| Blood, multiple sclerosis | Autoimmune encephalitis | 2 | 9 | 2 (1) | 2.7 | 0 | – | – | one source | |
| Blood, multiple sclerosis | Brain disorder | 1 | 9 | 1 (0) | 0.0 | 0 | – | – | – | |
| Blood, multiple sclerosis | Demyelinating disease of central nervous system | 4 | 9 | 3 (3) | 9.9 | 0 | – | – | untested | |
| Blood, multiple sclerosis | Multiple sclerosis | 18 | 9 | 9 (3) | 15.5 | 5 | 0 / 5 / 0 | 15.5 (15.5) | untested | |
| Blood, multiple sclerosis | Musculoskeletal system disorder | 1 | 9 | 1 (0) | 0.0 | 0 | – | – | – | |
| Blood, multiple sclerosis | Non-arteritic anterior ischemic optic neuropathy and long COVID-19 | 1 | 9 | 1 (1) | 2.7 | 0 | – | – | one source | |
| Blood, multiple sclerosis | Transverse myelitis | 1 | 9 | 1 (1) | 3.2 | 0 | – | – | one source | |
| Blood, rheumatoid arthritis | Cytomegalovirus infection | 30 | 48 | 21 (13) | 45.1 | 27 | 0 / 27 / 0 | 40.3 (45.1) | untested | Agreement untestable; no source reaches 40 alone |
| Blood, rheumatoid arthritis | Cytomegalovirus infection and rheumatoid arthritis | 3 | 48 | 3 (2) | 5.0 | 0 | – | – | untested | |
| Blood, rheumatoid arthritis | Rheumatoid arthritis | 8 | 48 | 7 (4) | 11.5 | 21 | 0 / 21 / 0 | 11.5 (11.5) | untested | |
| Blood, lupus | Systemic lupus erythematosus | 162 | 99 | 3 (3) | 140.0 | 7 | 0 / 7 / 0 | 136.4 (140.0) | ρ = 0.33 | Sources disagree |
| Heart | Arrhythmogenic right ventricular cardiomyopathy | 8 | 18 | 1 (1) | 19.2 | 19 | 0 / 19 / 0 | 16.5 (19.2) | one source | |
| Heart | Dilated cardiomyopathy | 52 | 18 | 1 (1) | 39.0 | 19 | 0 / 19 / 0 | 28.9 (38.7) | one source | |
| Heart | Non-compaction cardiomyopathy | 1 | 18 | 1 (1) | 3.7 | 0 | – | – | one source | |

### Supplementary Table 2 | Design tiers of the diseases in the eleven atlases (continued)

Tiers follow Box 1 and are given for each comparison, one disease in one tissue and cell type with at least five affected and five healthy donors. A disease without such a comparison is listed with 0. n_eff counts only the sources that hold both groups, in any number. Over the whole donor table it takes all tissues and cell types together and is an upper limit. n_eff per comparison counts donors with at least 50 cells of the type. Agreement of sources: ρ, consistency between sources with five donors on each side, from 4,000 random splits; one source, only one holds both groups; untested, too few donors or ceilings too low to compare; –, not applicable. Comparisons that reach 40 are graded limited where the sources disagree or were not shown to agree, or where agreement could not be tested and no single source reaches 40. Donor counts are those with a recorded source. Two diseases joined by 'and' were recorded for the same donors.

| Atlas | Disease | Affected donors | Healthy donors | Sources with the disease (with healthy donors) | n_eff, whole donor table | Comparisons | Adequate / limited / confounded | n_eff per comparison, median (highest) | Agreement of sources | Note |
|---|---|---|---|---|---|---|---|---|---|---|
| Ileum, rectum and blood | Crohn's disease | 124 | 280 | 29 (26) | 271.9 | 22 | 15 / 7 / 0 | 88.3 (225.4) | ρ = 0.83 | A further 1 affected and 17 healthy donors have no recorded source |
| Islets | Prediabetes syndrome | 14 | 14 | 5 (4) | 25.3 | 8 | 0 / 8 / 0 | 24.3 (25.3) | untested | A further 3 healthy donors have no recorded source |
| Islets | Type 2 diabetes mellitus | 12 | 14 | 4 (3) | 17.9 | 8 | 0 / 8 / 0 | 17.8 (17.9) | untested | A further 5 affected and 3 healthy donors have no recorded source |
| Kidney | Acute kidney injury | 40 | 88 | 2 (2) | 43.2 | 37 | 0 / 34 / 3 | 13.8 (20.1) | untested | |
| Kidney | Chronic kidney disease | 95 | 88 | 3 (3) | 77.3 | 50 | 0 / 46 / 4 | 17.7 (36.9) | untested | |
| Lung | Chronic obstructive pulmonary disease | 18 | 266 | 1 (1) | 43.2 | 12 | 0 / 10 / 2 | 18.5 (39.8) | one source | Calibration possible in 1 of the 2 confounded comparisons |
| Lung | Chronic rhinitis | 15 | 266 | 1 (1) | 10.0 | 5 | 0 / 2 / 3 | 0.0 (8.4) | one source | |
| Lung | COVID-19 | 60 | 266 | 5 (1) | 9.0 | 21 | 0 / 4 / 17 | 0.0 (6.9) | one source | Calibration possible in 8 of the 17 confounded comparisons |
| Lung | Cystic fibrosis | 22 | 266 | 1 (1) | 41.9 | 2 | 0 / 2 / 0 | 30.1 (32.2) | one source | |
| Lung | Hypersensitivity pneumonitis | 3 | 266 | 2 (2) | 11.2 | 0 | – | – | untested | |
| Lung | Interstitial lung disease | 10 | 266 | 4 (3) | 17.4 | 10 | 0 / 8 / 2 | 2.7 (4.0) | untested | Calibration possible in 2 of the 2 confounded comparisons |
| Lung | Lung adenocarcinoma | 10 | 266 | 2 (1) | 6.2 | 8 | 0 / 2 / 6 | 0.0 (3.6) | one source | Calibration possible in 5 of the 6 confounded comparisons |
| Lung | Lung large cell carcinoma | 1 | 266 | 1 (0) | 0.0 | 0 | – | – | – | |
| Lung | Lymphangioleiomyomatosis | 2 | 266 | 1 (0) | 0.0 | 0 | – | – | – | |
| Lung | Non-specific interstitial pneumonia | 3 | 266 | 1 (1) | 11.1 | 0 | – | – | one source | |
| Lung | Pleomorphic carcinoma | 1 | 266 | 1 (0) | 0.0 | 0 | – | – | – | |
| Lung | Pneumonia | 13 | 266 | 1 (0) | 0.0 | 2 | 0 / 0 / 2 | 0.0 (0.0) | – | Calibration possible in 2 of the 2 confounded comparisons |
| Lung | Pulmonary fibrosis | 55 | 266 | 5 (5) | 122.8 | 22 | 0 / 20 / 2 | 17.9 (63.9) | ρ = 0.49 | Sources not shown to agree; calibration possible in 1 of the 2 confounded comparisons |
| Lung | Pulmonary sarcoidosis | 2 | 266 | 1 (1) | 7.6 | 0 | – | – | one source | |
| Lung | Squamous cell lung carcinoma | 3 | 266 | 1 (0) | 0.0 | 0 | – | – | – | |
| Skin | Psoriasis | 3 | 3 | 1 (1) | 6.0 | 0 | – | – | one source | |

### Supplementary Table 3 | Datasets analysed

#### a | Single-cell datasets

Processed h5ad files from CZ CELLxGENE Discover (https://cellxgene.cziscience.com/collections/ followed by the collection ID).

| Dataset | Collection ID | Version ID | Publication (DOI) | Ref. |
| --- | --- | --- | --- | --- |
| Lung, Human Lung Cell Atlas (extended) | 6f6d381a-7701-4781-935c-db10d30de293 | 5f863718-02a6-46cb-83e7-52be988b915b | 10.1038/s41591-023-02327-2 | 1 |
| Blood, COVID-19 (COMBAT) | 8f126edf-5405-4731-8374-b5ce11f53e82 | 359ed2e3-7f6d-4ec4-9e4a-63113cfbcd84 | 10.1016/j.cell.2022.01.012 | 45 |
| Blood, lupus | 436154da-bcf1-4130-9c8b-120ff9a888f2 | c55dc602-d168-4d15-acc1-5de4f2f5d551 | 10.1126/science.abf1970 | 46 |
| Blood, rheumatoid arthritis | 3a518635-c062-4c66-a9bd-c4581a5e3c63 | 498b1730-9e9e-4901-87ad-2532d94ebe90 | 10.1126/scitranslmed.adt7214 | 47 |
| Blood, multiple sclerosis | 4f99649a-2021-47a3-9908-2b83c546cbc9 | 7aa13dfa-8e06-4152-b97b-86cbf4613d5a | 10.1126/sciimmunol.aei0178 | 48 |
| Kidney (KPMP) | 9c9d04c4-8899-417f-bb6f-6107dcadf14f | 06b8d9c2-0bde-48bd-88d9-730993fc95e2 | 10.1101/2025.09.26.678707 (bioRxiv) | 49 |
| Heart | e75342a8-0f3b-4ec5-8ee1-245a23e0f7cb | 6d0b8b8a-2b22-4578-b8ee-8ca4ab893594 | 10.1126/science.abo1984 | 50 |
| Ileum, rectum and blood (IBDverse) | 7f7fdf50-aa0e-4a6f-979c-53655cac9d5d | e3460364-c300-4616-9923-3a0224894998 | 10.1038/s41586-026-10627-z | 51 |
| Islets | 58e85c2f-d52e-4c19-8393-b854b84d516e | 464a2c70-ebab-48c2-818d-be44c0a9c29e | 10.1038/s44318-026-00744-w | 52 |
| Skin | b1fd6a09-eb76-44ca-822d-68318548094c | 75eae05f-4f07-4518-a434-ea0a0d7ac616 | 10.1038/s41419-021-03724-6 | 53 |
| Artery | db70986c-7d91-49fe-a399-a4730be394ac | ad9f52c0-054b-4dc5-944c-46c376a544cf | 10.1038/s41467-025-63202-x | 54 |
| Blood, independent cohort (AIFI) | 60a2676d-9f37-46cc-9b02-c7370a53be9c | 924554e2-d893-4015-be86-017e96fab55b | 10.1038/s41586-025-09686-5 | 86 |
| Lung, interstitial lung disease (independent atlas) | 07e12576-b41b-4350-adfc-059bfc4328ea | c3d9262e-0dc5-4eca-bf20-56e6d96d0306 | 10.1038/s41588-024-01702-0 | 82 |
| Brain, PsychAD MSSM | 84ce6837-548d-4a1f-919f-0bc0d9a3952f | 0e853475-e298-4b09-881a-ed0b60d5a8c9 | 10.1038/s41597-025-04687-5 | 62 |
| Brain, PsychAD RADC | 84ce6837-548d-4a1f-919f-0bc0d9a3952f | 54293783-669c-410e-919d-474960f8761b | 10.1038/s41597-025-04687-5 | 62 |
| Brain, SEA-AD | 1ca90a2d-2943-483d-b678-b809bf464c30 | c2b49431-9288-4d94-8ca5-f6723b72217e | 10.1038/s41593-024-01774-5 | 63 |
| Brain, microglia cohort | f6ea32cb-a10e-46ba-ba39-38d469c9cade | 21a0c6d5-658c-434e-a479-1e51504aec5c | 10.1038/s41588-026-02716-6 | 64 |
| Brain, Resilience | 0d35c0fd-ef0b-4b70-bce6-645a4660e5fa | 7bfa165b-b3af-4f84-9a89-ca22d3e093f3 | 10.1038/s41467-026-68920-4 | 65 |
| Brain, Rexach | c53573b2-eff4-4c5e-9ad0-b24d422dfd9b | aa87f914-07e0-48aa-b915-8de906c95baf | 10.1016/j.cell.2024.08.019 | 66 |

#### b | Corpus and bulk data

All data are open access.

| Dataset | Accession or address | Ref. |
| --- | --- | --- |
| CELLxGENE Discover corpus, 1,635 human datasets | https://api.cellxgene.cziscience.com/curation/v1/datasets | 2 |
| TCGA–GTEx matrix (UCSC Xena Toil) | https://toil.xenahubs.net; TcgaTargetGtex_rsem_gene_tpm (TCGA against GTEx), TcgaTargetGtex_gene_expected_count (GEO cohorts against GTEx), TcgaTargetGTEX_phenotype and probeMap_gencode.v23.annotation.gene.probemap | 8, 9, 56, 57 |
| Idiopathic pulmonary fibrosis, lung (103 patients, 103 controls) | GEO GSE150910 | 58 |
| Idiopathic pulmonary fibrosis, lung, second cohort (46 IPF and 26 control profiles; some donors were profiled more than once) | GEO GSE134692 | 60 |
| Active tuberculosis, blood (53 patients, 50 controls) | GEO GSE107994 | 59 |
